# The Biology is in the Tails: Skewness and Upregulation in Single-Cell Transcriptomics

**DOI:** 10.64898/2026.11.27.769800

**Authors:** Nina Gilshteyn, Eric J. Deeds

## Abstract

The ability to measure gene expression levels across the genome has revolutionized our understanding of biological processes. The high dimensionality and complexity of these data have necessitated the development of complex pipelines for analysis, and most studies of differential gene expression have focused on highly transformed versions of the underlying count distributions (e.g. normalized and log-transformed). Although some work has been done to characterize the underlying UMI counts, most of these efforts have focused on fitting the data to parametric distributions, like Zero-Inflated Poisson or Zero-Inflated Negative Binomial models. Here, we focus on a non-parametric analysis of these distributions and develop a simple and interpretable statistic to characterize the degree of skew they exhibit. This approach, which compares the means and medians of the distributions, revealed that the vast majority of highly-expressed genes in single-cell datasets are dominated by a small population of cells with comparatively high levels of expression. The dominance of these highly expressing cells could not be explained by a variety of simple null hypotheses, including the idea that some cells are either express all genes at a higher level. Nor do modern clustering tools reorganize cells to form groups of highly expressing cells whose count distributions lack these highly expressing cells. More interestingly, however, we found that biologically meaningful changes in gene expression between conditions are often driven by a change in these “tails” of the distributions. Across a wide variety of comparative studies, including datasets that focus on disease, biological covariates like sex, or even direct genetic perturbations, many genes that show large shifts in their mean expression correspond to cases where comparatively small numbers of cells express the gene at a much higher level. We found that these effects can be missed by traditional statistical tests, suggesting the need to consider tail shifts when performing differential gene expression analyses. Our findings indicate that common conceptual pictures of changes in mRNA levels do not conform to available single-cell data, and indicate that further work must be done to mechanistically understand the nature of differential gene regulation.

## Introduction

Over the past 10 years, a plethora of new technologies have been developed that allow for the characterization of the mRNA levels of hundreds to thousands of genes in individual cells. This includes sequencing-based techniques, commonly referred to as single-cell RNA-sequencing (scRNA-seq), including the popular droplet-based 10X platform or plate-based tools like ParseBio (Zheng et al., 2017; Rosenberg et al., 2018; Xie et al., 2024; Colino-Sanguino et al., 2024). scRNA-seq typically measures the expression of all genes in the genome, thus giving a comprehensive picture of the gene expression patterns that characterize complex tissues at the single-cell level. Microscopy-based approaches like MERFISH or the 10X Xenium platfrom target 100s to 1000s of genes but provide potentially higher measurement accuracy and also include important spatial information (Chen et al., 2015; Xia et al., 2019; Janesick et al., 2023; Marco Salas et al., 2025). Regardless of the particular experimental technique used, there are now thousands of freely-available datasets, collected in databases like the Gene Expression Omnibus, that characterize how mRNA copy numbers are distributed across large populations of individual cells (Clough et al., 2024).

Since the pioneering work of Jacob and Monod in the 1960s, it has been clear that differential regulation of gene expression, particularly at the mRNA level, is one of the primary drivers of biological responses to changes in the environment or perturbations like disease (Jacob and Monod, 1961; Gasch et al., 2000; Golub et al., 1999; Perou et al., 2000). Early tools used to characterize these changes, ranging from Northern blots to microarrays to bulk RNA-sequencing, could only focus on changes in average expression across conditions. While helpful, such techniques obviously cannot characterize how the *distribution* of gene expression might shift in a population of cells, and thus it was impossible to characterize how changes in mean gene expression were actually reflected in the population. The single-cell technologies described above obviously overcome this limitation, but they also entail a number of significant challenges. Foremost among these is the sheer size of the datasets they generate: a typical modern scRNA-seq experiment characterizes 20,000 or more genes in tens of thousands to millions of individual cells. As such, there are simply too many gene expression distributions in such a dataset to visually assess all of them, and the inherent dimensionality of the data makes many computations difficult (the so-called “curse of dimensionality”) (Imoto et al., 2022; Ding et al., 2018). As such, a more-or-less consensus pipeline of transformations and dimensionality reduction steps has emerged in order to facilitate downstream analyses like cell-type clustering, pseudotime trajectory inference, and Differential Gene Expression (DGE) analysis (Stuart et al., 2019; Trapnell et al., 2014; Van den Berge et al., 2020).

Almost every modern single-cell transcriptomics approach reports the number of unique transcripts of a given gene that are found in each individual cells, usually based on the “Unique Molecular Identifier” (UMI) barcoding strategy in scRNA-seq (Kivioja et al., 2012; Islam et al., 2014; Macosko et al., 2015; Klein et al., 2015; Zheng et al., 2017). This approach aims to reduce PCR amplification artifacts and report the number of unique mRNA molecules that were originally captured within a cell (Kivioja et al., 2012; Islam et al., 2014). MERFISH and other microscopy-based techniques are inherently single-molecule approaches, and thus also measure the number of unique copies of an mRNA present within an individual cell in the image. As mentioned above, however, analysis of this raw count data is extremely uncommon. Instead, most pipelines first perform a “Counts per Million” (CPM) normalization, which divides each individual count by the total number of counts observed in each individual cell and then multiplies the result by a factor that generally ranges from 10^4^ to 10^6^. These CPM values are then subjected to a log transformation, log (CPM + 1), where the 1 is “pseudocount” added to deal with the fact that most CPM values in most cells are 0. These normalized and transformed values are used for a variety of downstream analyses, such as the selection of a set of Highly Variable Genes (HVGs), cell type clustering, Differential Gene Expression (DGE) analysis, psuedotime inference, etc. (Brennecke et al., 2013; Butler et al., 2018; Stuart et al., 2019; Soneson and Robinson, 2018; Trapnell et al., 2014).

There have been some attempts to analyze the raw count distributions, but these have focused mostly on determining whether particular parametric models are able to fit the data. Given the prevalence of 0 counts, most of this work has focused on fitting Zero-Inflated models, like the Poisson (ZIP) or Zero-Inflated Negative Binomial (ZINB), but have also included the Beta-Poisson distribution that arises naturally from the stochastic Telegraph Model of mRNA expression (Pierson and Yau, 2015; Risso et al., 2018; Vu et al., 2016; Peccoud and Ycart, 1995; Kim and Marioni, 2013). While this work has shown that these parametric models provide a more-or-less effective fit to many of the genes measured in scRNA-seq studies, there has been considerably less focus on the overall *shape* of these distributions, and what that shape might mean for our understanding of the underlying biology. In other words, ZIP or ZINB distributions can look quite different depending on the parameters, and even if they are a “good fit” for the underlying UMI counts, it is not clear what the distributions themselves actually look like.

In this work, we used a variety of non-parametric approaches to characterize UMI count distributions. Chief among these is a simple statistic we term the “weight,” which compares the median and the mean of the distribution. Analysis of this statistic, and the closely related non-parametric skewness, indicated that the vast majority of count distributions are heavily right-skewed. In other words, for most of these distributions, especially those where genes are expressed at a high level, the average expression is driven by a relatively small population of cells with high UMI counts. We found that this high degree of skewness could not be explained by a variety of null hypotheses, including the hypothesis that these “highly expressing” cells were simply those cells that had more UMI counts overall. We also found that these highly skewed distributions were present in datasets consisting of single cell lines, and in pure cell-type clusters, suggesting that the skewness here is not due entirely to cells in distinct states.

We also considered how the shape of UMI distributions changes in response to perturbations or changes in condition, i.e. changes in gene expression between a wild type animal and a disease model. The classical expectation we would have here is that there would be a *modal shift*, where the change in average gene expression is accompanied by a shift in the peak of the distribution. For many genes, however, we found that changes in mean expression levels were driven by a *tail shift*. In other words, rather than most cells changing their expression up or down in response to a perturbation, there is a change in a small population of cells that express the gene at a much higher level. To quantify and categorize tail-shifts, we developed an additional simple statistic we term the ‘metaweight’ that compares the magnitude of the effect size when using the mean or median as the measure of centrality. We found that, across a wide range of perturbations including disease models, targeted overexpression studies, sex differences, and drug treatment, among others, the majority of genes with a large change in mean expression showed a shift in the tail of the distribution, rather than a shift in the mode. We also found that popular statistical tests for DGE, which are often implicitly based on a modal shift paradigm, can fail to detect meaningful changes in mean expression driven by these changes in the tails. Our work suggests a new conceptual framework for understanding changes in gene regulation at the RNA level and provides a simple statistical approach for characterizing how count distributions change in response to perturbations or disease.

## Results

### Using means and medians to summarize skewness across many genes

As discussed above, most characterizations of single-cell count distributions have relied on fitting the data to parametric models, such as zero-inflated Poisson or zero-inflated negative binomial distributions (Jiang et al., 2022; Risso et al., 2018; Eraslan et al., 2019). Here, we instead describe the shapes of these distributions directly, without assuming a functional form. Even a cursory look at histograms of counts for individual genes shows that many are heavy-tailed, much like the distribution of wealth in a population, where most people hold little and a few hold a large share (Sinha, 2006). In other words, a small set of cells express the gene at a relatively high level.

Fig. 1A shows count distributions for three genes with well-established roles in defined cell populations, each drawn from a different dataset and measurement platform. To the left is the count distribution for *Rho*, which encodes rhodopsin, the light-sensitive pigment of rod photoreceptors (Kefalov, 2012; Zhen et al., 2023), taken from a multiplexed scRNA-seq study of gene expression in the eye. We call this the 4plex eye dataset (10x Genomics, 2022). Although the eye contains many cell types, one would expect the rods to form a distinct group expressing *Rho* at some typical level, that is, a second non-zero mode in the distribution. Instead, most cells express little or no rhodopsin, while a small number express hundreds to thousands of copies, with no distinct cluster in between (Fig. 1A, left). In the middle is the histogram for *HLA-DPA1*, which encodes the alpha chain of the MHC class II molecule HLA-DP and is expressed by antigen-presenting cells such as activated dendritic cells, B cells, and macrophages (Owen et al., 2013). This data was taken from the BD Rhapsody platform to profile gene expression in human peripheral blood mononuclear cells (BD Rhapsody PBMCs) (Mair et al., 2020). Because peripheral blood contains these cell types, one would expect them to form distinct groups each expressing *HLA-DPA1* at some typical level. Instead, most cells express little or none of the gene, and a small number trail off into a long tail of high counts (Fig. 1A, middle). Finally, the histogram on the right is for *Gabbr1*, which encodes GABAB1, the GABA-binding subunit of the GABAB receptor (Gassmann et al., 2025); this data was taken from a MERFISH measurement of the mouse brain by Vizgen (Vizgen, 2021; Littman et al., 2021). Because GABAB receptors are central to inhibitory signaling in the brain, one would expect a defined population of neurons in this tissue to express *Gabbr1* at a typical level. Instead, most cells are at low counts and a small number extend into a long tail (Fig. 1A, right). We plotted each distribution with both a linear and a logarithmic Y axis; the logarithmic axis makes the cells in the tail easier to see. In all three cases, one would generally expect a distinct group of cells with a characteristic level of expression, yet the data show a heavy-tailed distribution instead. One consequence of these tails is the fact that neither the mean nor the median effectively characterize the distribution: for instance, the mean expression of *HLA-DPA1* is only 1.5, but many cells express tens or even hundreds of copies of this mRNA (Fig. 1A).

**Figure 1.**
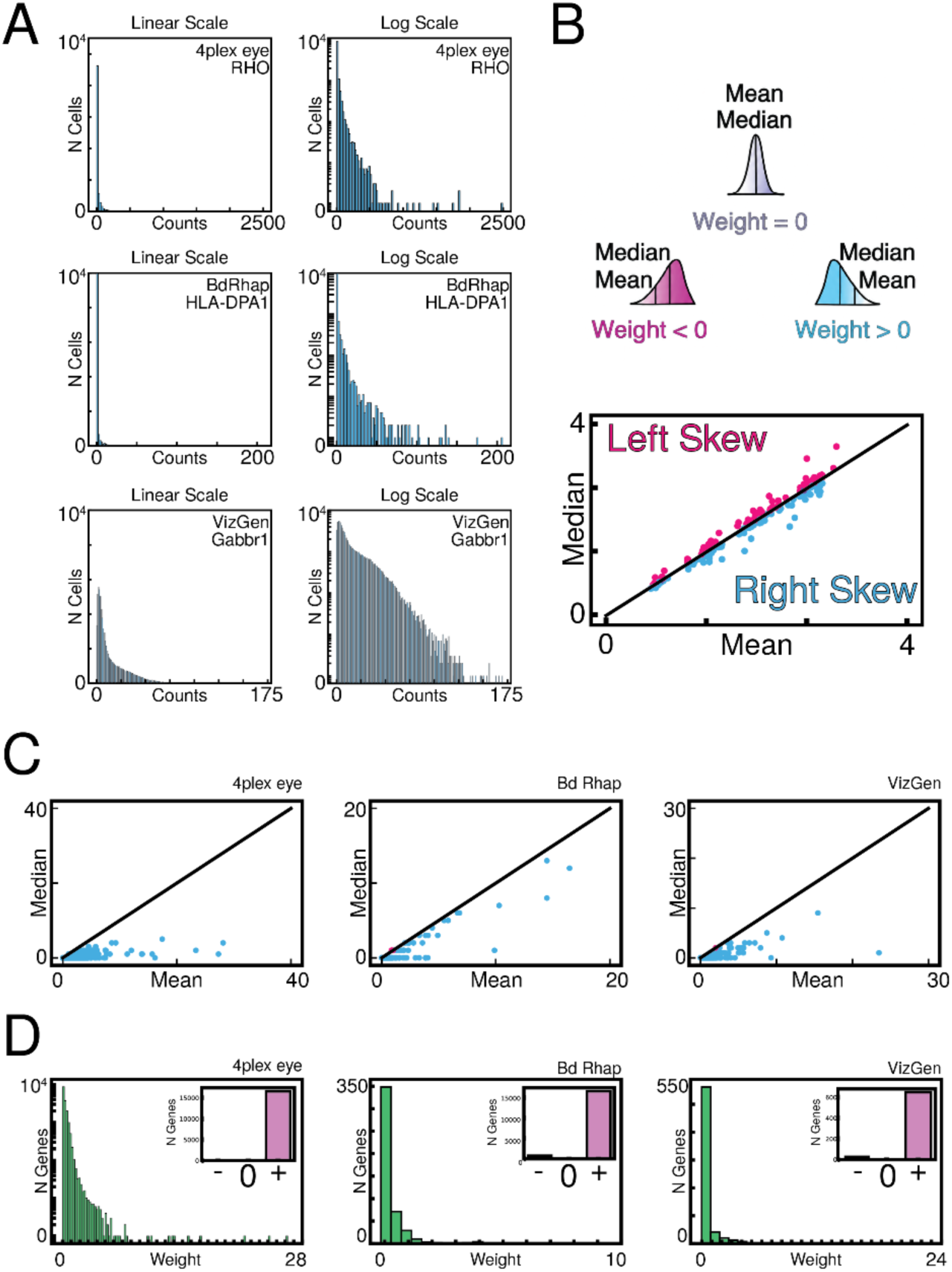
The difference between the mean and median summarizes asymmetry in single-cell transcript counts. **A.** Counts of Rho in the 4plex eye dataset, HLA-DPA1 in BD Rhapsody PBMCs, and Gabbr1 in the Vizgen dataset. The same counts are shown with linear and logarithmic cell-frequency axes. **B.** Schematic of gene weight, defined as the mean minus the median. **C.** Each point represents one gene. Points below the diagonal have positive weight. **D.** Distributions of gene weights for the three datasets in **C.** Insets count genes with negative, zero, or positive weight.

The examples shown in Fig. 1A demonstrate that certain biologically-relevant genes exhibit this kind of heavy-tailed behavior. A typical scRNA-seq dataset, however, contains data for around 20,000 genes, which makes inspecting the histogram of every gene impractical. Characterizing these distributions at scale thus requires a summary statistic that captures at least some aspect of this behavior for thousands of genes at once. For a symmetric distribution, the mean and the median are generally nearly equal. In contrast, when a distribution is right-skewed, the tail typically pulls the mean above the median, and the reverse holds for a left-skewed distribution (Fig. 1B; von Hippel, 2005). This suggests a natural way to summarize skewness across many different histograms simultaneously: namely, simply plotting the mean of each distribution vs. its median. In this plot, with the mean on the x-axis and the median on the y-axis, points below the y = x line represent right-skewed distributions, while points above it represent left-skewed distributions. We call this visualization a SkewPlot; it shows the direction of skew for every gene in a dataset in a single panel.

### Characterizing skewness in single-cell count distributions

To characterize skewness across an entire dataset, we first generated a SkewPlot for the 4plex eye data (Fig. 1C, left). Each point on this plot corresponds to an individual gene in the dataset, and we see that essentially all the genes in this dataset are below the line. The fact that there is a lot of overlap between the points, particularly at low values of the mean and median, makes it difficult to quantify how many genes are in each area, or how far away they are from the y = x line that indicates a symmetric distribution. We thus created a simple summary statistic that we call the “weight” by subtracting the median from the mean (Fig. 1B). In other words, the weight of a gene is the difference between its mean and median expression across a population of cells. The sign of the weight corresponds to the direction of the skew, and the magnitude corresponds to the size of the effect the outliers have on pulling the mean away from the median. The weight can also be understood as the vertical distance of a given gene above or below the y = x line in the SkewPlot. To quantify how many genes fall on, above, and below the line, we calculated the weight of every gene in each dataset and plotted the distribution of weights (Fig. 1D).

We found that most weights in these datasets were small and positive, placing those genes slightly below the y = x line on the SkewPlot, and genes seldom had a weight of zero or a negative weight (Figs. 1C and D, left). The distribution of weights is itself right-skewed: most genes have weights close to zero, but a long tail extends to genes with weights well above 1, whose means lie far above their medians (Fig. 1D, left). Note that any gene with a median of zero and at least one nonzero count must have a positive weight. As such, genes in this dataset generally do not have symmetric distributions, and most have right-skewed distributions similar to those in Fig. 1A.

To test whether this observation held on a different sequencing platform and capture chemistry, we generated a SkewPlot for the BD Rhapsody PBMC data (Fig. 1C, middle and right). These data recapitulated our findings in the 4plex eye data: almost all genes fell below the line, and the distribution of weights was again right-skewed, with most weights small and positive and a tail of larger values (Fig. 1D, middle). To test whether the same property appears in data from an imaging-based technology, we generated a SkewPlot for the Vizgen data (Fig. 1C, right). Multiplexed error-robust fluorescence *in situ* hybridization, or MERFISH, uses a combinatorial labeling scheme to identify single mRNA molecules in fluorescence microscopy images, allowing the technique to quantify the copy numbers of hundreds of genes in individual cells in situ (Chen et al., 2015). Because the counts are performed *in situ*, MERFISH avoids artifacts that might arise during tissue dissociation or mRNA extraction in the “capture-and-sequence” approach taken by 10x Genomics, BD Rhapsody, and other scRNA-seq platforms; it also sidesteps the problems associated with mapping short sequencing reads.

Similar to our results from sequencing-based techniques, we found that almost all the genes in the VizGen dataset were right-skewed, and some had rather extreme separation between the mean and the median, including a gene with a weight over 20 (Fig. 1D, right). In all three datasets, which span three tissues and both sequencing- and imaging-based measurement, almost all genes have means slightly to the right of the median, and a considerable subset of those genes have means that are substantially farther to the right. This suggests that a large number of genes in these datasets are considerably right-skewed.

### Right-skewed transcript count distributions persist beyond sampling variation and simple count-based null models

While the observations in Fig. 1A suggest that this behavior might be widespread, it is unclear *a priori* whether this might arise from trivial considerations about the nature of count distributions and the measurement technologies that generate them. We first assessed whether the observed separation between mean and median could arise from sampling variation alone. For each gene, we resampled cells with replacement and computed 99.9% bootstrap confidence intervals for the weight. A positive lower confidence bound indicates that the entire interval lies above zero, establishing a positive weight despite sampling noise. Most genes in BdRhap and nearly all genes in VizGen had positive lower bounds (Fig. 2A). Thus, for a substantial fraction of genes measured by either platform, the observed mean-median separation was robust to resampling.

**Figure 2.**
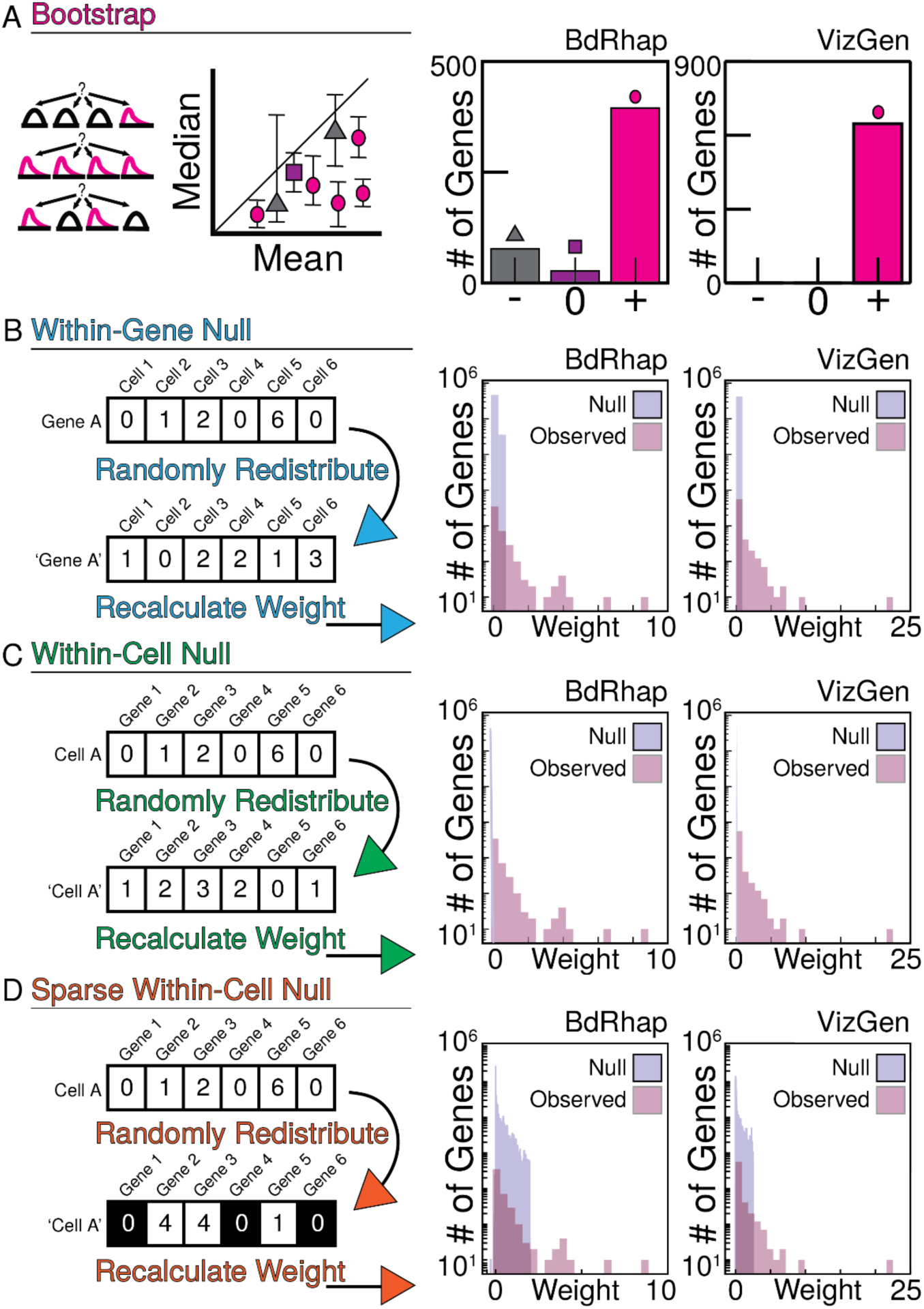
Observed gene weights compared with bootstrap estimates and three count-redistribution null models. **A.** Cells were resampled to obtain a 99.9% bootstrap interval for each gene’s weight. Bars group genes by the sign of the lower bound in the BD Rhapsody and Vizgen datasets. **B–D.** Observed and simulated weight distributions after redistributing each gene’s transcripts across cells (B), each cell’s transcripts across all genes (C), or each cell’s transcripts among its detected genes (D).

We next asked whether positive weights could arise simply from the discrete, nonnegative nature of transcript counts. The null hypothesis here is that counts within each gene are allocated to cells uniformly at random, so that any observed separation between mean and median is a consequence of strict positivity rather than of preferential enrichment in particular cells. In other words, the skewness we observe might reflect nothing more than the basic mathematical properties of count data with strictly positive values. To test this, we pooled each gene’s observed counts across cells and redistributed them uniformly at random among cells, preserving the gene’s total abundance while removing any preferential allocation (Fig. 2B). By construction, this procedure preserves the mean for each gene while destroying any non-uniform association between counts and cell identity. In both datasets, the randomized weights were concentrated near zero, while the observed distributions extended to substantially larger positive values. It is thus unlikely that the observed genes with highly positive weights are simply the result of the underlying nature of the count distributions themselves.

Because total transcript counts can vary considerably among cells, we then tested whether heterogeneity in total cellular count alone could generate the observed weights. The null hypothesis in this case is that the skewness we observe is due to differences in total UMI counts among cells, which could reflect variation in cell size, overall transcriptional activity, or capture efficiency. In other words, the high-weight genes might simply correspond to genes that happen to be expressed in “large” or “high-count” cells. To test this, we redistributed each cell’s counts randomly across genes, preserving its total count while removing the original association between counts and gene identity (Fig. 2C). By construction, this within-cell null preserves differences in total counts among cells while destroying the specific allocation of counts to genes. Nevertheless, the resulting weights remained concentrated near zero in both datasets, while many observed weights were substantially larger. Cellular count heterogeneity alone was therefore insufficient to reproduce the observed distributions.

The within-cell null allocates counts to genes not originally detected in a cell. To account for the limited set of genes detected in individual cells, we used a sparse within-cell null that restricted reassignment to genes with nonzero observed counts in that cell (Fig. 2D). This procedure preserved each cell’s transcript total and restricted the pool of recipient genes to its original detected set. The resulting null distributions were broader than those from unrestricted within-cell randomization, yet many observed weights still extended well beyond the main range of the sparse null. Combining cellular count heterogeneity with this constraint on transcript allocation did not therefore fully reproduce the large positive weights observed in either dataset.

Together, these analyses show that the large positive weights of many genes are not explained by sampling variation, uniform allocation of nonnegative counts, heterogeneity in cellular transcript totals, or redistribution restricted to detected genes. The agreement between sequencing-based and imaging-based measurements supports the interpretation that biologically-relevant transcript enrichment in subsets of cells contributes to the observed right-skewed distributions. As such, it is natural to ask what biological or technical mechanisms could give rise to such enrichment; the present controls rule out the simplest count-based explanations but do not identify the underlying source.

### Isolating cell types does not recover more symmetric distributions

One interpretation of the data in Fig. 1 is that the skew simply reflects a mixture of cell types, each expressing a gene at its own typical level. To test this, we first turned to cell lines, which by design consist of a single cell type. We examined three cell-line datasets: Raji cells, dasatinib-treated K562 cells, and Kasumi cells (10x Genomics, 2021; Shevade et al., 2025; Zhang et al., 2026). Note that all of these datasets were multiplexed in such a way that the cell line of origin for each cell is known *a priori*, allowing us to plot the count histograms for genes only in cells from a single biological source. Interestingly, the genes we examined remained right-skewed in every case, with most cells at low counts and a small number in a long tail. This was true for *GAPDH* in Raji cells, *HBG2* in K562 cells, and *MPO* in Kasumi cells (Fig. 3A). Beyond these few example genes, we also saw similar weight distributions to those we observed in Because a cell line has no mixture of distinct cell types to explain the spread, the skew observed here cannot be a simple consequence of pooling together cells of very different types. This suggests that isolating a single cell type does not automatically eliminate right-skewed distributions.

**Figure 3.**
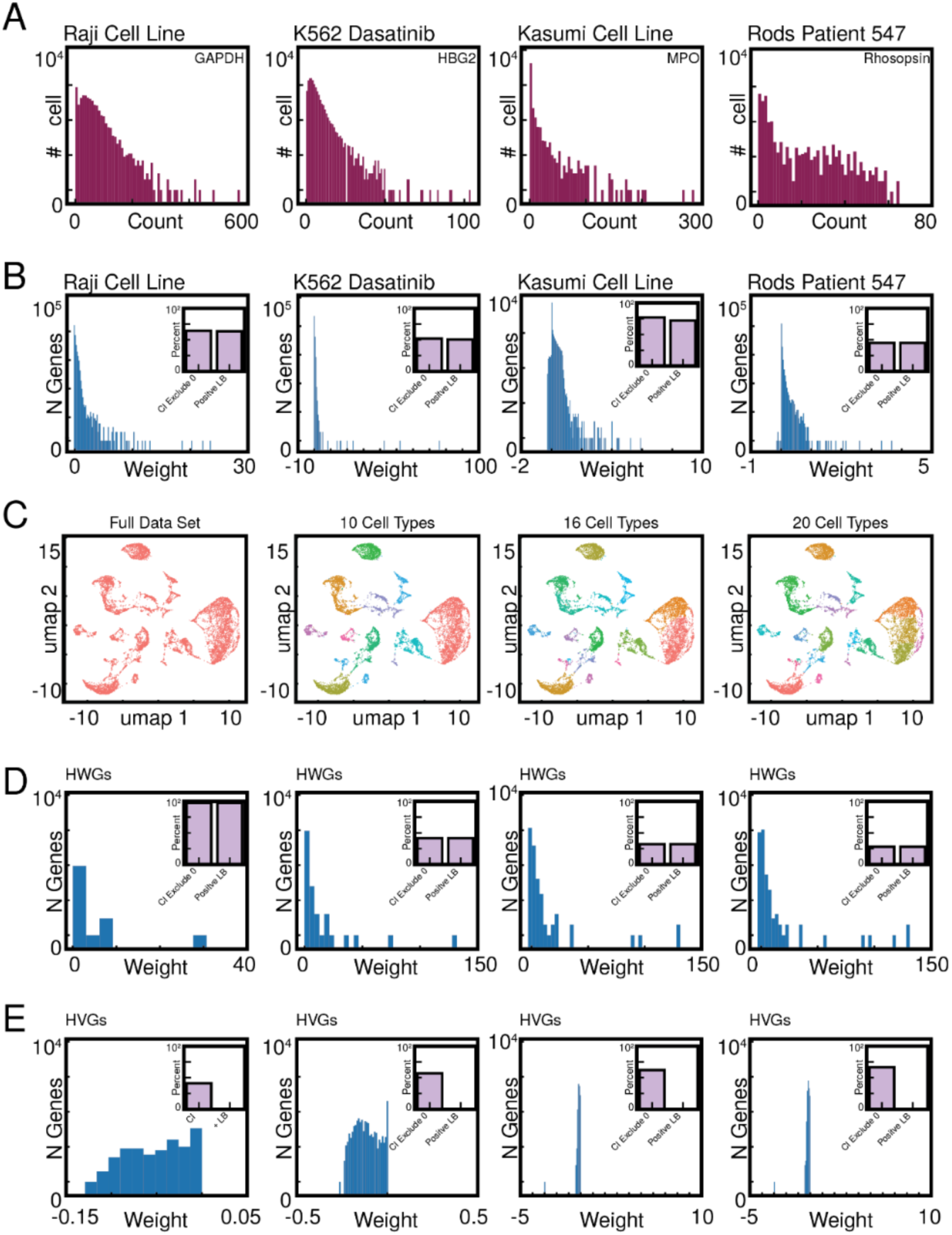
Positive gene weights persist within cell lines and clustered cell populations. **A.** Count distributions for GAPDH in Raji cells, HBG2 in dasatinib-treated K562 cells, MPO in Kasumi cells, and rhodopsin in rod cells from patient 547. **B.** Gene-weight distributions for the corresponding populations. **C.** UMAP of the full dataset and the same projection colored by cluster at resolutions yielding 10, 16, and 20 groups. **D, E.** Weight distributions for the top 100 highly weighted genes (D) and highly variable genes (E). Insets in B, D, and E summarize the bootstrap intervals relative to zero.

The data for cell lines is, of course, obtained on cells grown *in vitro* in cell culture, and so might not reflect the biological reality of count distributions for individual cell types in a complex tissue. Unfortunately, there are very few available datasets where the cell types are known *a priori* based on orthogonal information. To overcome this, we took two strategies. The first was to consider a dataset including eye cells from human patients (Menon et al., 2019). Given that rod cells are very unique in terms of their gene expression (including being the only cells that should express the *RHO* gene), we reasoned that this cell type would be relatively straightforward to annotate. We thus extracted only cells that the authors annotated as rod cells and analyzed gene expression within that subpopulation. We found that weight distribution for genes expressed just in these inferred rod cells was again very similar to that observed for the entire datasets considered in Fig. 1 (Fig. 3B), suggesting that the heavy-tailed behavior we observe is not purely a consequence of combining data from cells of very different types *in vivo*.

The second approach we took was to use the standard pipeline to cluster cells into cell types. Specifically, we took 10X-based snRNA-seq data from kidneys of female mice (Xiong et al., 2023) and applied CPM normalization, log-transformation, HVG identification and PCA prior to using Leiden to cluster the cells into putative cell-type groups. Because the number of cell types is highly sensitive to the resolution parameter used to generate the clusters (Hao et al., 2024), we considered three resolutions, producing 10, 16, and 20 cell-type groupings respectively, and in each case the same overall arrangement of cells was preserved in the UMAP projection while finer group boundaries were drawn (Fig. 3C). We calculated the weight of every gene within each cluster and overlaid the resulting distributions across all clusters at every resolution. Because bootstrapping every gene was not feasible, we computed bootstrap confidence intervals for the top 100 highly weighted genes (HWGs) and the top 100 highly variable genes (HVGs). The HWGs retained large positive weights at every resolution, and their lower confidence bounds remained above zero, whereas HVG weights sat near zero or below (Figs. 3D and E). In other words, finer clustering does not make the count distributions perfectly symmetric, and the distinction between HWGs and HVGs persists regardless of grouping resolution. This suggests that skewness is a property of the count distributions themselves, not a consequence of unresolved cell types.

### Differentially expressed genes often correspond to tail shifts

The above analysis demonstrates that gene expression distributions often show a significantly large right skew relative to multiple null hypotheses and across a variety of technologies and animal species. Of course, the vast majority of gene expression studies focus not just on characterizing the levels of mRNA, but rather on how those levels change in response to some perturbation. As mentioned in the introduction, historically these changes were measured using bulk techniques like Southern/Western blots and more recently bulk RNA-seq. These technologies only report averages, and as a result the field generally conceptualizes up- or down-regulation as corresponding to “modal shifts,” where the bulk of the population moves along with the average. Given that count distributions are often right-skewed and heavy-tailed, however, upregulation could theoretically correspond to changes in a small population of cells in the tail of the distribution that significantly impact the average. It is currently unclear if most genes that respond to a given perturbation do so through a modal shift or a tail shift.

To test whether tail shifts can explain biologically meaningful changes in gene expression, we developed an additional simple statistic we term the “metaweight” that compares the change in the median to the change in the mean. Say we have two conditions, *A* and *B*, which might correspond to, say, WT animals and a disease model, respectively. If we have some gene *X*, then we define the metaweight for that gene as:

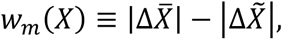

where 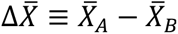 is the difference in the average number of mRNA counts for gene *X* between the two conditions, 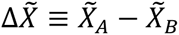 is similarly the difference in medians, and | · | is the absolute value. The intuition here is that a modal shift will produce similar changes in mean and median and thus a metaweight around zero; a significant change in the tails, however, will produce a much larger change in the mean than the median, leading to a positive metaweight. The sign and magnitude of the metaweight thus provide information about the extent to which a given change in average is likely to be driven by a shift in the tails vs. a shift in the mode of the distribution. The absolute values allow us to employ the same statistic regardless of whether the gene is up- or down-regulated in condition *A* vs. condition *B*.

### Many well-known genes are upregulated through tail shifts

To examine how expression changes are distributed across cells, we identified a set of studies using different experimental techniques to characterize the transcriptional response to various types of perturbations at the single-cell level (Table 1, Fig. 4). This included MERFISH data on human liver cancer responses to drug treatment, ParseBio data on a mouse model of lung cancer, BD Rhapsody data from different human Acute Myeloid Lukemia cell lines, and 10X Genomics data for a mouse model of nematode infection and sex differences in the mouse kidney (Magen et al., 2023; Patnaik, 2025; Zhang et al., 2026; Yang et al., 2025; Xiong et al., 2023). We also analyzed several 10X genomics datasets measuring the response to direct genetic perturbations, including data on a micro-RNA knockdown in human IPSC-derived cardiomyocytes, ZEB1 knockdown in human T cells, and CRISPR perturbation of human embryonic stem cells. A full description of these datasets may be found in Table 1 (Esfandyari et al., 2022; Qian et al., 2021; Pulecio et al., 2026).

**Figure 4.**
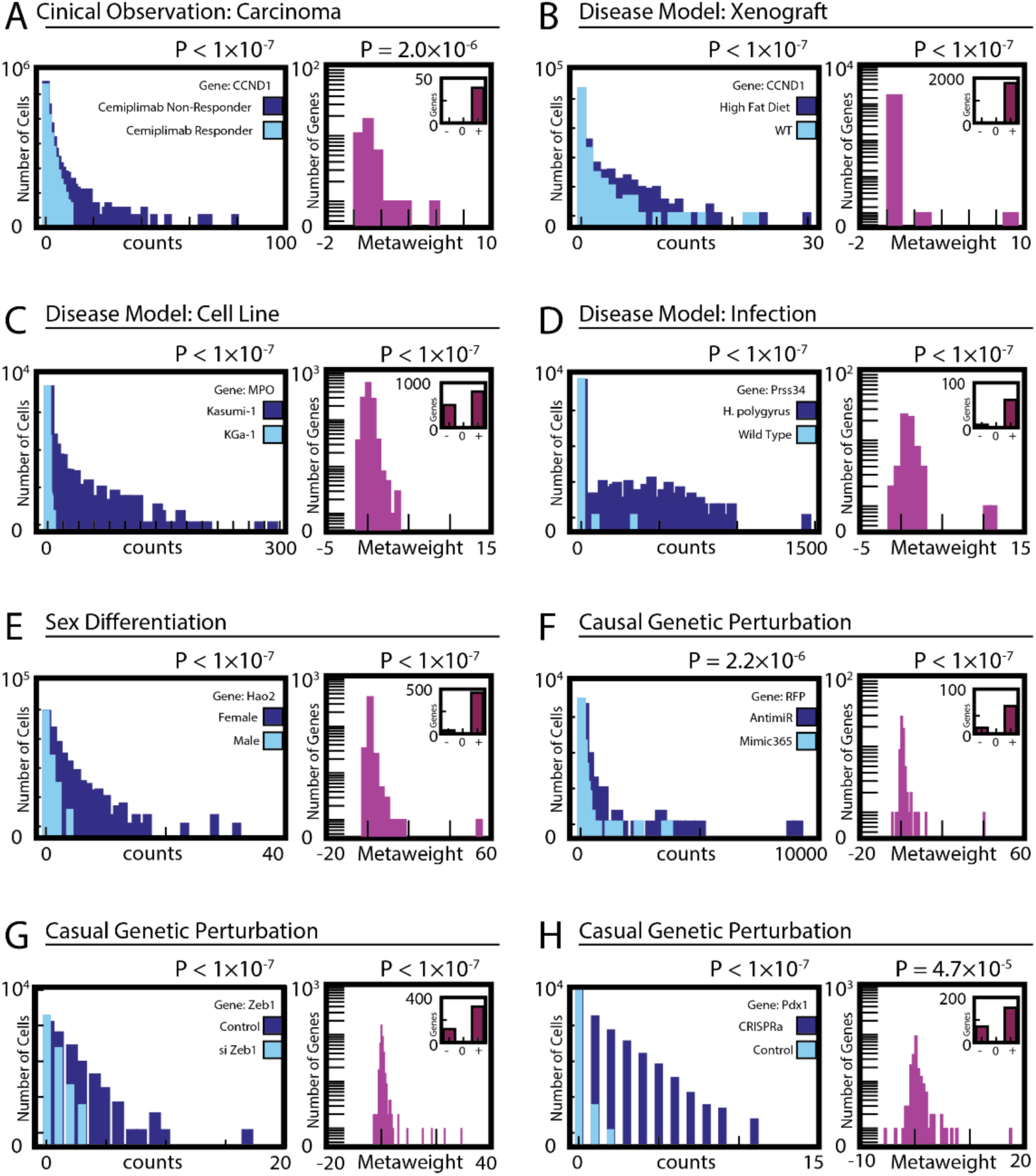
Changes in the tails of transcript count distributions across eight biological comparisons. Left panels show counts for a selected gene in each condition. Right panels show metaweights for differentially expressed genes with an absolute change in mean of at least one count. Insets group genes by the sign of their metaweight. **A.** CCND1 in a cemiplimab responder and non-responder. **B.** Ccnd1 in lung tumors from mice on high-fat and control diets. **C.** MPO in Kasumi-1 and KG-1a cells. **D.** Prss34 in CD8+ T cells after helminth infection and in controls. **E.** Hao2 in female and male kidney nuclei. **F.** RFP after mimic-365 or anti-miR-365 treatment. **G.** ZEB1 after control or ZEB1 siRNA treatment. **H.** PDX1 in the CRISPRa comparison. Table 1 identifies the datasets. Table 2 gives the two tests shown above each pair of plots.

**Table 1.**
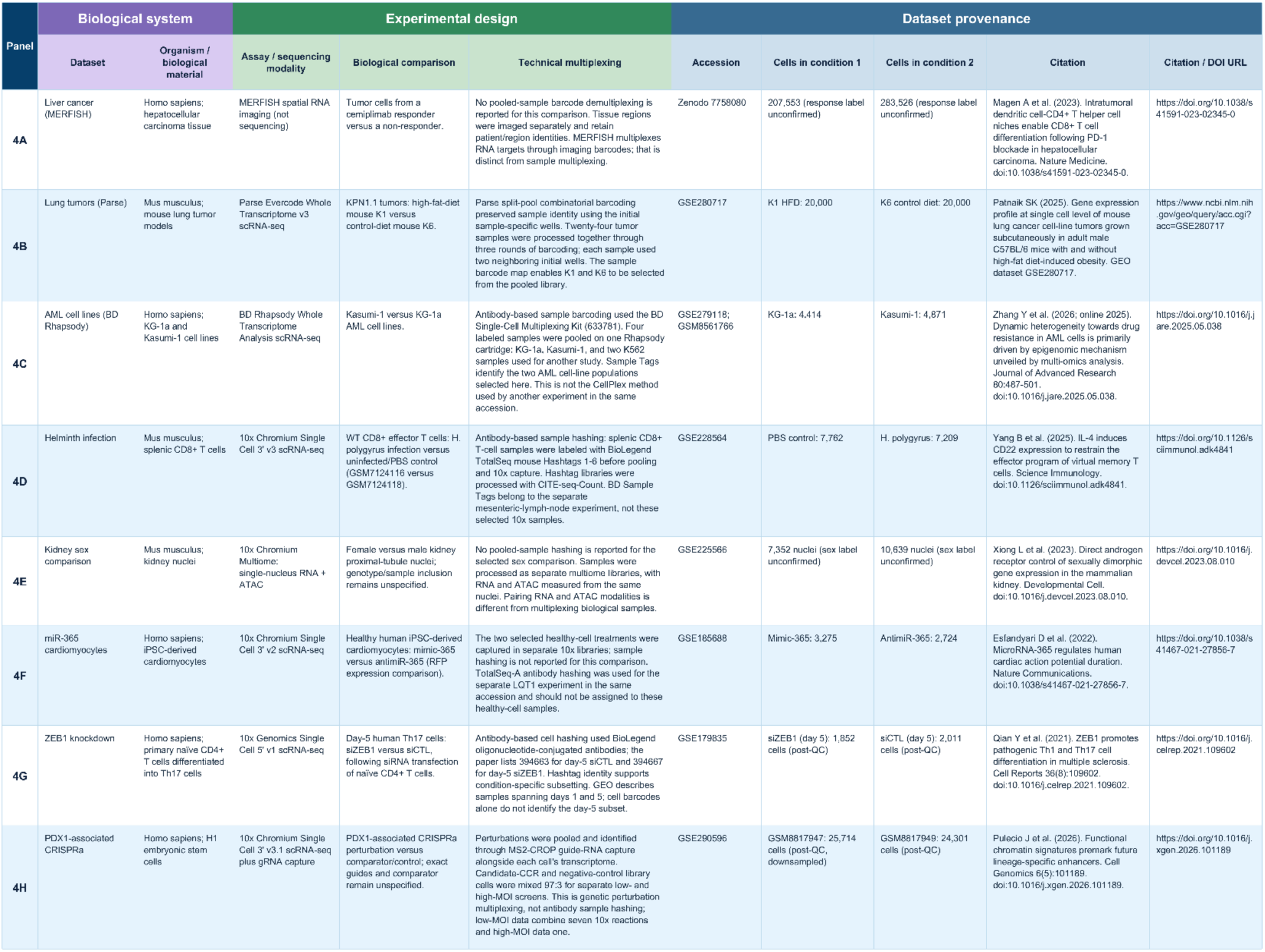
Experimental design and provenance of the eight comparisons in **Figure 4**. Rows follow panels A–H. Each row identifies the biological material, assay, conditions compared, multiplexing procedure, accession, and cell or nucleus counts. Where the assignment of a count to a condition is uncertain, the table gives the reported count and flags the label.

**Table 2.**
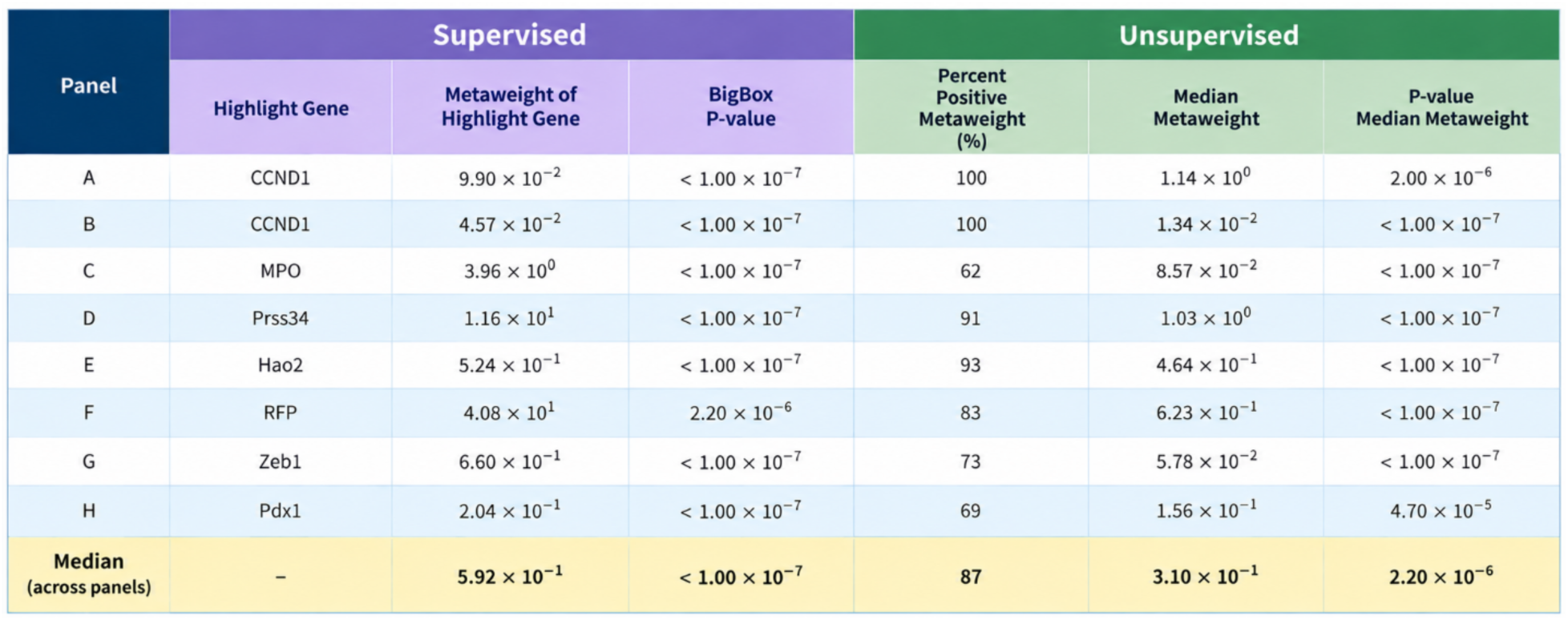
Gene-level and dataset-level tests for tail shifts in **Figure 4**. The supervised analysis reports the metaweight and resampling P value for the highlighted gene in each panel. The unsupervised analysis reports the percentage of retained genes with positive metaweight, the median metaweight, and its permutation P value. The final row gives the median across panels.

| **Panel** | **Supervised** |  |  | **Unsupervised** |  |  |
|  | **Highlight Gene** | **Metaweight of Highlight Gene** | **BigBox P-value** | **Percent Positive Metaweight (%)** | **Median Metaweight** | **P-value Median Metaweight** |
|---|---|---|---|---|---|---|
| A | CCND1 | 9.90 × 10<sup>−2</sup> | < 1.00 × 10<sup>−7</sup> | 100 | 1.14 × 10<sup>0</sup> | 2.00 × 10<sup>−6</sup> |
| B | CCND1 | 4.57 × 10<sup>−2</sup> | < 1.00 × 10<sup>−7</sup> | 100 | 1.34 × 10<sup>−2</sup> | < 1.00 × 10<sup>−7</sup> |
| C | MPO | 3.96 × 10<sup>0</sup> | < 1.00 × 10<sup>−7</sup> | 62 | 8.57 × 10<sup>−2</sup> | < 1.00 × 10<sup>−7</sup> |
| D | Prss34 | 1.16 × 10<sup>1</sup> | < 1.00 × 10<sup>−7</sup> | 91 | 1.03 × 10<sup>0</sup> | < 1.00 × 10<sup>−7</sup> |
| E | Hao2 | 5.24 × 10<sup>−1</sup> | < 1.00 × 10<sup>−7</sup> | 93 | 4.64 × 10<sup>−1</sup> | < 1.00 × 10<sup>−7</sup> |
| F | RFP | 4.08 × 10<sup>1</sup> | 2.20 × 10<sup>−6</sup> | 83 | 6.23 × 10<sup>−1</sup> | < 1.00 × 10<sup>−7</sup> |
| G | Zeb1 | 6.60 × 10<sup>−1</sup> | < 1.00 × 10<sup>−7</sup> | 73 | 5.78 × 10<sup>−2</sup> | < 1.00 × 10<sup>−7</sup> |
| H | Pdx1 | 2.04 × 10<sup>−1</sup> | < 1.00 × 10<sup>−7</sup> | 69 | 1.56 × 10<sup>−1</sup> | 4.70 × 10<sup>−5</sup> |
| **Median**<br>**(across panels)** | **–** | **5.92 × 10<sup>−1</sup>** | **< 1.00 × 10<sup>−7</sup>** | **87** | **3.10 × 10<sup>−1</sup>** | **2.20 × 10<sup>−6</sup>** |

For each dataset, we first analyzed a set of genes that are known to be involved in the biological response. For instance, Magen et al. studied treatment of recurrent Hepatocellular Carcinoma (HCC) with Cemiplimab, a PD1 blocker that prevents immune suppression by cancer cells and should thus reduce tumor growth (Magen et al., 2023). Specifically, they used a variety of single-cell technologies, including MERFISH, to investigate transcriptomic biomarkers that explain why some tumors in human patients respond to Cemiplimab and others do not (Table 1). In this case, we focused on the expression of the cyclin *CCND1*, which is critical for cellular progression from G1 to S phase and, like many cyclins, is implicated in cancer progression and severity (Evans et al., 1983; Uzbekov and Prigent, 2022; Motokura et al., 1991; Vermeulen et al., 2003). Perhaps not surprisingly, *CCND1* is upregulated in the tumor of a non-responding patient relative to a responding patient. Intriguingly, this upregulation corresponds not to a wholesale modal shift of the population to higher count values, but rather a notable shift in the tail of the distribution (Fig. 4A). To test the statistical significance of this difference in the tails, we performed a permutation test on the metaweight between these two distributions and found a highly significant p-value (*P* < 10^−7^, Table 2). This significantly larger change in the mean relative to the median suggests that the difference in *CCND1* expression in these resistant tumors is not uniform across the population, but rather confined to a fairly small population of cells that express the gene at a much higher level relative to the levels observed in the responding tumor (Fig. 4A).

To test whether this observation might hold in another system, we considered data from another recent study from a mouse xenograft model, specifically comparing tumor growth and transcriptional responses in mice fed a high-fat diet compared to mice that were fed a normal diet (Table 1, Patnaik, 2025). The authors found significantly higher rates of tumor growth and disease progression in mice on the high-fat diet, and they used the ParseBio scRNA-seq platform to characterize transcriptional differences between the high-fat and WT tumors. We analyzed *Ccnd1* expression in this dataset as well, and again found a statistically-significant tail shift (Fig. 4B, *P* < 10^−7^, Table 2). Thus, in both human patients studied using MERFISH and the mouse xenograft model using ParseBio, the upregulation of *CCND1/Ccnd1* that accompanies greater disease severity corresponds to a shift in the tails of the distribution (Figs. 4A and B).

We next considered a recent dataset that used the BD Rhapsody platform to compare the single-cell transcriptomes of two Acute Myeloid Leukemia (AML) cell lines, KG-1a and Kasumi-1 (Table 1, Zhang et al., 2026). These cancer-derived cell lines represent two very different stages of differentiation, with KG-1a reflecting a less differentiated, more stem-like state, while Kasumi-1 cells are multipotent, with their developmental trajectory constrained toward the granulocyte and macrophage lineages. (Skopek et al., 2023). As such, these two cell lines differ in the expression of a number of well-known marker genes. For instance, *MPO* is a granulocyte marker that has been shown in bulk studies to be highly expressed in Kasumi-1 cells but not KG-1a cells (Skopek et al., 2023). As with the two examples described above, *MPO* upregulation in Kasumi-1 cells corresponds not to a global shift in the population but rather a dramatic increase in the tail (Fig. 4C, *P* < 10^−7^, Table 2). So even for this well-validated marker gene expressed in *in vitro* cell culture, we see a tail shift rather than the sort of modal shift that one would expect.

To test whether tail shifts are present in diseases beyond cancer, we next analyzed a dataset from mice infected with the helminth *Heligmosomoides polygyrus,* a parasitic nematode that is used as the standard model for chronic intestinal helminth infection in mice (Yang et al., 2025). Specifically, the authors used the 10X genomics platform to characterize gene expression in CD8⁺ effector T-cells from these infected mice and compare them to non-infected controls (Table 1) (Yang et al., 2025). We focused on the gene *Prss34*, which encodes mast cell protease 11 and is known to play a role in the response to helminth infection (Lefrançais et al., 2014; Hashimoto et al., 2010). This gene is strongly upregulated in infected mice relative to uninfected controls, with the upregulation corresponding to a massive shift in a subset of cells in the population (Fig. 4D, *P* < 10^−7^, Table 2). The study in question focused on IL-4 cytokines and IL-4α receptors, both of which are known to be upregulated in helminth infection, and we also saw small but statistically significant tail shifts with both the *Il4* and *Il4ra* genes in this dataset (Fig. S1). Note that this dataset focuses on a very specific subpopulation of cells, and so this tail shift characterizes specifically how CD8⁺ effector T-cells respond to infection.

We next considered differences that are not related to disease or disease models. To investigate sex differentiation in the murine kidney, Xiong et al. (2023) used the 10X Genomics platform to perform single-nucleus RNA sequencing on proximal tubule cells from male and female mice (Table 1, Xiong et al., 2023). They found that *Hao2* is upregulated in female proximal tubules, and validated this finding using RNA FISH with RNAscope. As with the above examples, analysis of the count distributions revealed that *Hao2* is upregulated by a tail shift (Fig. 4E, *P* < 10^−7^, Table 2). Interestingly, the confirmation of this upregulation with FISH suggests that the signal observed in the RNAscope could be due to high expression in a subset of cells, rather than a global shift in the population in female proximal tubule cells relative to those from males.

The examples above involve endogenous genes responding to some perturbation, and while shifts in gene expression are certainly correlated with the biological change in question, direct causal relationships are difficult to fully establish. In other words, it is hard to establish exactly how the epigenetic changes that accompany perturbations like disease or infection might ultimately result in the change in gene expression observed in scRNA-seq. The expression of a non-endogenous gene, however, is far less causally ambiguous: introducing a gene that is absent in the control directly induces a change in expression. As such, it is natural to ask whether the elevated expression of a non-endogenous gene would itself be heavy-tailed. Esfandyari et al. performed scRNA-seq on iPSC-derived cardiomyocytes transfected with either mimic-365 or anti-MiR365 (Table 1, Esfandyari et al., 2022). Interestingly, both transgenes expressed RFP as a reporter to allow the authors to characterize successful transfections, and the RFP mRNA was sequenced in their experiment. Not only did RFP show a right-skewed and heavy-tailed distribution in both cases, the difference in RFP expression between the anti-MiR and Mimic365 conditions corresponded to a tail shift (Fig. 4F, *P* < 10^−6^, Table 2). The tail shift in RFP, an experimentally introduced reporter in a relatively well-defined cell population, suggests that biological mechanisms governing gene expression can generate both heavy-tailed distributions and the tail shifts we observe.

The previous experiment used viral vectors to introduce a non-endogenous gene, which could introduce confounding factors. In addition to expressing a transgene, it is of course also possible to directly reduce mRNA levels using antisense technology, bypassing downstream effects entirely. In other words, antisense directly reduces the number of mRNA copies rather than triggering a downstream reduction as a consequence of a perturbation. To test this, we used data from Qian *et al*., who transfected human naive CD4+ T cells with siCTL or si*ZEB1* before Th17 differentiation (Table 1, Qian et al., 2021). At day 5 of differentiation, they used cell surface markers to isolate the Th17 cells and compared *ZEB1* expression between groups to confirm knockdown. *ZEB1* was reduced in the knockdown, and this reduction corresponded to a tail shift rather than a population-wide downregulation (Fig. 4G, P<10⁻⁷, Table 2). *ZEB1* was the direct target of siRNA knockdown, demonstrating that the effect of targeted gene suppression can follow a tail shift rather than a modal shift.

Rather than directly manipulating the transcriptome, a gene can also be upregulated using CRISPR activation (CRISPRa) to increase the frequency of transcription initiation. Pulecio *et al*. increased the expression of *PDX1* in human embryonic stem cells by opening its chromatin region using CRISPRa (Table 1, Pulecio et al., 2026). We examined the distributions of *PDX1* counts in the control and CRISPRa conditions and found a tail shift (Fig. 4H, P<10⁻⁷, Table 2). This result was robust even after conservatively removing doublets from the data. The tail-shift effect produced by inducing transcriptional initiation in this dataset suggests that some mechanism at the level of chromatin could underlie the high cell-to-cell heterogeneity observed in scRNA-seq data as well as the tail shifts observed in Figs. 4A-G.

### Most genes that show significant increases in expression exhibit tail shifts

The genes highlighted in Figs. 4A-H had functional roles that were established largely before single-cell sequencing became widely used. These genes thus correspond to a set of knowledge-driven choices for interesting genes that could be made based on the literature and without reference to the single-cell data itself. Most single-cell datasets, however, are analyzed not by looking at the distributions of known marker genes in different conditions, but rather by using a variety of data-driven techniques to find sets of genes whose expression is likely to be different between all cells in two different conditions, between cells of a certain type across conditions, etc. (Soneson and Robinson, 2018; Finak et al., 2015; Crowell et al., 2020; Squair et al., 2021). Such lists of genes are then often analyzed using pathway and ontology enrichment tools such as PANTHER, Gorilla, and KEGG (Mi et al., 2013; Eden et al., 2009; Kanehisa and Goto, 2000), with the goal of identifying particular biological processes that are influenced by the perturbation in question. While the specific marker genes we highlighted in Fig. 4 all exhibited tail shifts, it is unclear if most of the genes whose expression differs significantly between conditions would exhibit similar behavior.

To test this, we generated a list of differentially expressed genes for each dataset in Fig. 4 using the FindMarkers function in Seurat (Hao et al., 2024) with its default settings, which applies the Wilcoxon Rank-Sum test to log-transformed and CPM normalized count data (Methods). For each dataset, we retained genes with a Bonferroni-adjusted p-value below 0.05 and, for our initial analysis, focused on genes with a change in mean greater than or equal to one. This allowed us to consider changes that were both statistically significant and correspond to an increase (or decrease) of at least one mRNA copy per cell, on average, thus representing changes that are more likely to have a biologically meaningful impact. We then calculated the metaweight of each retained gene. In every dataset, the distribution of these metaweights is shifted toward positive values (Figs. 4A-H, right panels). The fraction of genes with positive metaweights ranged from 62% in the AML cell line dataset to 100% in the liver cancer and lung tumor datasets, with a median of 87% positive across all comparisons (Figs. 4A-H, insets; Table 2). The median metaweight was also positive in every dataset (Table 2). Put differently, for most of the genes that a standard analysis identifies as differentially expressed, and that have at least a modest actual increase or decrease in expression, the mean changes more than the median.

We next tested whether the fact that the median metaweight was positive in each study was statistically significant. To do this, we leveraged the inherently paired nature of the metaweight itself: each individual gene has both a change in mean and a change in median. We can thus compare the magnitude of those changes, i.e. |*ΔX̄*| vs. |*ΔX̃*|: when the metaweight is positive, that of course corresponds to a |*ΔX̄*| that is larger than the |*ΔX̃*|. We used a simple permutation test to ask: how likely would it be to observe the number of positive metaweights that we did in any given dataset under the null hypothesis that there was a 50-50 chance of any given metaweight being positive (Methods). For six of the eight datasets (corresponding to Figs. 4B-G), none of the 10 million replicates produced a median metaweight as large as or more extreme than the observed value, giving a p-value below 1 in 10 million (*P* < 10^−7^). For the liver cancer and PDX1-associated CRISPRa datasets, the frequencies were 20 and 470 in 10 million, respectively (*P* = 2.0 × 10^−6^, *P* = 4.7 × 10^−5^; Figs. 4A and H, Table 2). Thus, at least for these data, a statistically significant majority of the genes with appreciable changes in mean expression correspond to tail shifts.

One interesting aspect of the above analysis is the fact that not all genes that are differentially expressed have shifts in the tail, even if the change in mean expression is larger than one. Several example histograms for non-tail shift genes from these datasets are discussed in Table S1 and Figs. S2–S4 in the Supplementary information. Many of these genes exhibit shifts in the mode, thus conforming to a more intuitive picture of upregulation, although some exhibit changes in both the mode and the tails. The existence of these examples strongly suggests that nothing about the various single-cell measurement techniques used to generate these distributions *guarantees* that changes must be reflected in tail shifts. In other words, the fact that many, if not most, genes with large changes in expression involve changes in the tail is unlikely to be an artifact of the measurement technology.

When we relax the constraint that the change in mean be larger than or equal to 1, we still see that the majority of genes have a positive metaweight, but there are more cases with that are 0 or negative (Fig. S5). Regardless, it is clear that, for many genes, the regulatory changes that accompany a variety of biological scenarios like disease, sex differences, or engineered changes in gene expression ultimately impact only a minority of cells in the population, rather than corresponding to a global shift in the distribution (Fig. 4).

### Wilcoxon multiple-testing correction can conceal meaningful tail shifts

The Wilcoxon rank-sum test is the default test for differential expression in standard scRNA-seq pipelines (Luecken and Theis, 2019), and in Seurat its P-values are Bonferroni-corrected across every gene in the dataset (Hao et al., 2024). While other, more complex statistical approaches are available (Crowell et al., 2020; Squair et al., 2021; Li et al., 2022), it is nonetheless common for researchers to use this default Wilcoxon rank-sum test to perform differential expression analyses (Soneson and Robinson, 2018; Butler et al., 2018). By its nature, the rank-sum test tracks how many cells are shifted to higher expression in one condition vs. another, but not *how far* they shift: for instance, once a cell expresses more copies of a gene than any cell in the other group, it contributes the same amount to the test whether it expresses 30 copies or 3,000. As such, it is natural to ask whether genes that fail the corrected Wilcoxon test nonetheless show large, well-resolved shifts in the tail. To test this, we used the standard rank-sum test, implemented using the FindMarkers function in Seurat (Hao et al., 2024), to compute corrected P-values for every gene in all the datasets in Table 1 and plotted the P-value vs. the change in mean between conditions for each gene (Fig. S6). We identified a number of cases where the Wilcoxon test gave an insignificant P value but the change in mean was relatively large. We selected five genes across three different datasets that showed the largest changes in the mean among genes with “non-significant” Wilcoxon adjusted P values, and in all of these cases found potentially meaningful shifts in the tails of the distributions (Fig. 5; Table 3). To determine if these changes in the tails were significant for these five cases, we performed a straightforward resampling test using the metaweight as our statistic (see Methods), and found highly significant P values in all five cases (Fig. 5). Note that while we did not directly Bonferroni or Benjamini-Hochberg correct these results, all the cases in Fig. 5 would survive such correction in a dataset with 20,000-40,000 genes. This finding suggests that the rank-sum test, which ignores these changes in the tails, might miss some changes in gene expression that are biologically important.

**Figure 5.**
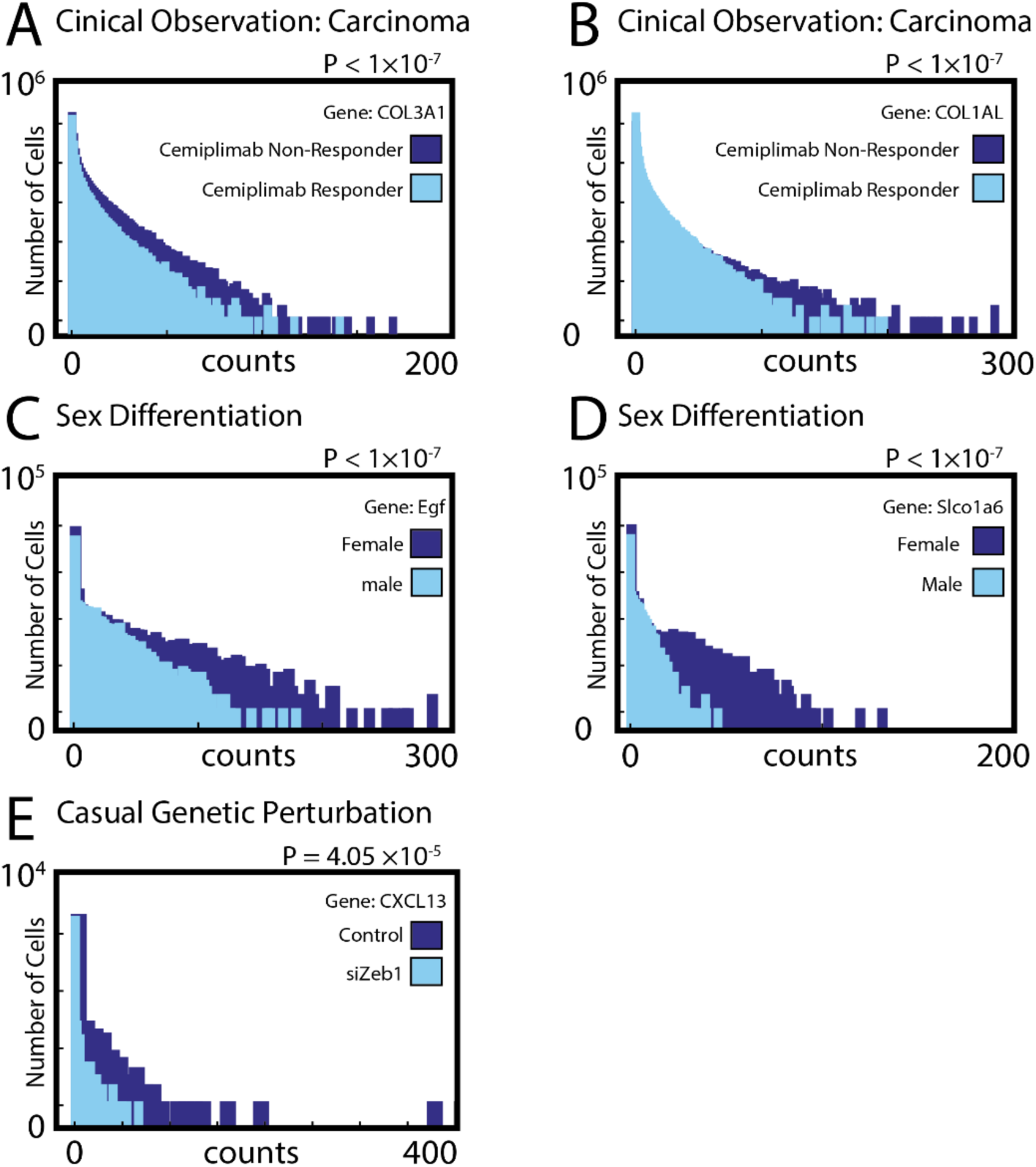
Tail shifts in genes that do not survive Wilcoxon multiple-testing correction. Each panel shows histograms of the counts of one gene in two conditions, with the number of cells on a logarithmic axis; the P value above each panel is from the metaweight test. **A.** COL3A1 in a cemiplimab non-responder and a responder from the hepatocellular carcinoma MERFISH dataset (NRvR). **B.** COL1A1 in the hepatocellular carcinoma dataset. **C, D.** Egf and Slco1a6 in nuclei from female and male mouse kidneys. **E.** CXCL13 in human Th17 cells treated with control siRNA or with siRNA against ZEB1. In every panel the median is unchanged between conditions, and the difference lies in the tail of the distribution (Table 3).

**Table 3.**
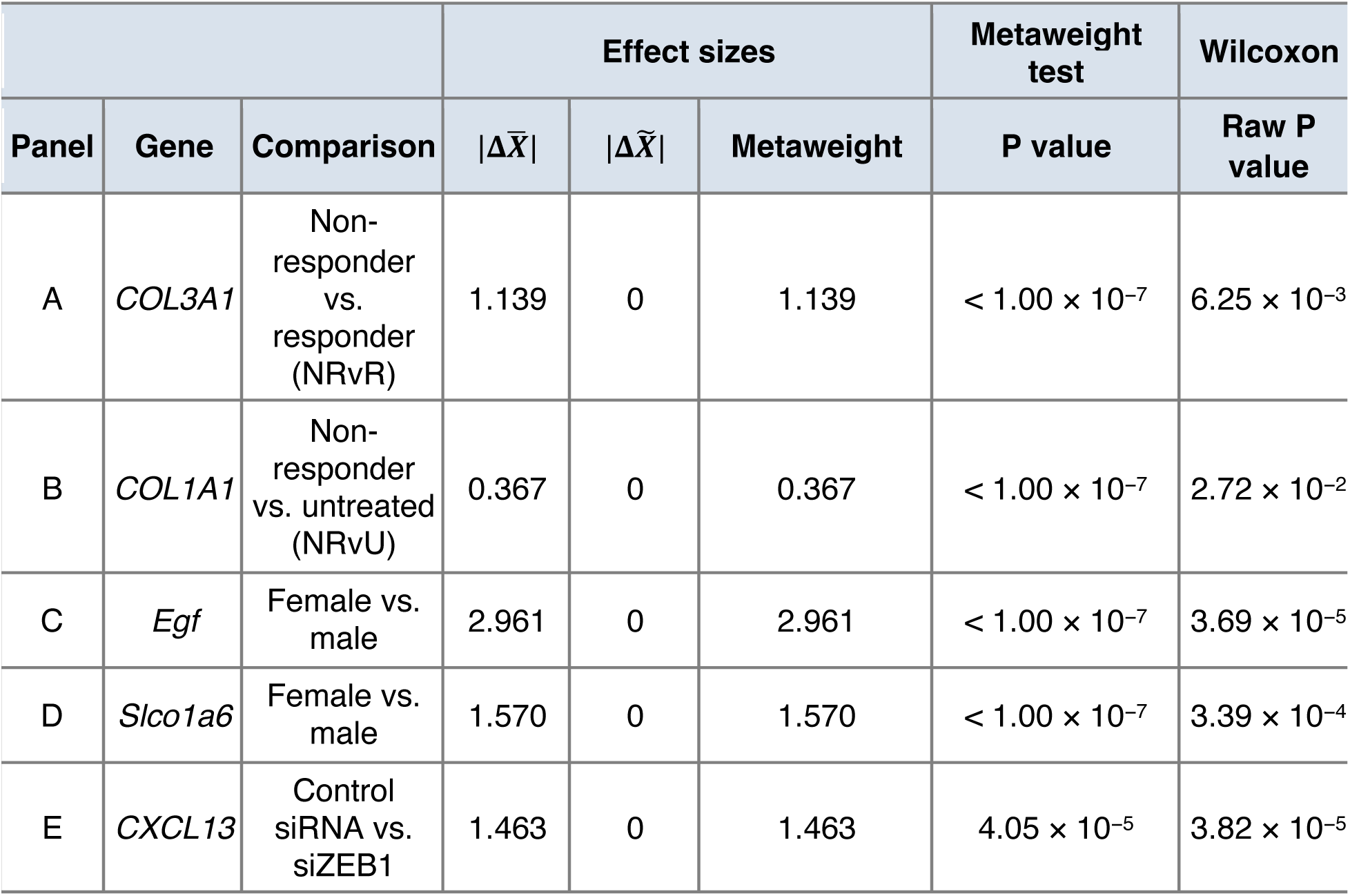
Changes in mean and median, metaweights, and P values for the genes in **Fig. 5**. Absolute changes are |Δmean| and |Δmedian|, in counts per cell (per nucleus for the kidney data); the metaweight is |Δmean| − |Δmedian|. Because no gene showed any change in the median, each metaweight equals the absolute change in mean. Wilcoxon rank-sum P values were computed with Seurat FindMarkers (Hao et al., 2024); adjusted values are Bonferroni-corrected across all genes in each dataset. Metaweight P values are the fraction of 10 million simulations, each drawing both groups with replacement from the pooled cells of the two conditions, that produced a metaweight as large as or more extreme than the observed value; P < 1 × 10^−7^ indicates that no simulation did so. All five metaweight P values are below the Bonferroni threshold for five tests at α = 0.01 (2 × 10^−3^). Effect sizes are rounded to three decimal places and P values to three significant figures. NRvR, non-responder vs. responder; NRvU, non-responder vs. untreated; each comparison is between two individual patients.

|  |  |  | **Effect sizes** |  |  | **Metaweight test** | **Wilcoxon** |
| **Panel** | **Gene** | **Comparison** | **\|Δ*X̄*\|** | **\|Δ*X̃*\|** | **Metaweight** | **P value** | **Raw P value** |
|---|---|---|---|---|---|---|---|
| A | *COL3A1* | Non-responder vs. responder (NRvR) | 1.139 | 0 | 1.139 | < 1.00 × 10<sup>–7</sup> | 6.25 × 10<sup>–3</sup> |
| B | *COL1A1* | Non-responder vs. untreated (NRvU) | 0.367 | 0 | 0.367 | < 1.00 × 10<sup>–7</sup> | 2.72 × 10<sup>–2</sup> |
| C | *Egf* | Female vs. male | 2.961 | 0 | 2.961 | < 1.00 × 10<sup>–7</sup> | 3.69 × 10<sup>–5</sup> |
| D | *Slco1a6* | Female vs. male | 1.570 | 0 | 1.570 | < 1.00 × 10<sup>–7</sup> | 3.39 × 10<sup>–4</sup> |
| E | *CXCL13* | Control siRNA vs. siZEB1 | 1.463 | 0 | 1.463 | 4.05 × 10<sup>–5</sup> | 3.82 × 10<sup>–5</sup> |

To evaluate the potential biological impact of these changes in the tails, we analyzed several of these genes in greater detail. The first two examples in Fig. 5 are taken from the Hepatocellular Carcinoma (HCC) MERFISH dataset (Magen et al., 2023). *COL1A1* and *COL3A1* encode the α1 chains of type I and type III collagen, respectively, which are the major fibrillar collagens of the extracellular matrix (Bourgot et al., 2020). Our analysis indicates that, despite the adjusted P value of 1 returned by the Wilcoxon rank sum test, both genes show significant up-regulation in the tails in the patient whose cancer was resistant to treatment by Cemiplimab compared to the patient whose cancer was not (Figs. 5A and B). Interestingly, a recent study showed that inhibiting collagen signaling sensitized otherwise resistant tumors to PD-1 immunotherapy in a mouse model of HCC (Wei et al., 2022), indicating that collagen signaling may play a critical role in the efficacy of these drugs. The fact that the standard Wilcoxon rank-sum test did not detect a significant up-regulation of these two collagens in a patient unresponsive to Cemiplimab could have serious implications. Interestingly, Magen *et al*. did not examine *COL3A1* or *COL1A1*, nor did they discuss collagen at all; their clustering analysis centered on a different set of marker genes (Magen et al., 2023). Such an omission could lead investigators to underestimate the importance of collagen-mediated signaling in this particular clinical outcome.

The same pattern holds for the dataset from Xiong et al., 2023 which compared gene expression in kidney cells between male and female mice. Interestingly, we found that the critical growth factor *Egf* was upregulated in *female* mice, despite the fact that its receptor, *Egfr*, is known to be upregulated in male mice and has been implicated in the well-known increased risk for kidney injury and disease in male animals (Zhang et al., 2019) (Fig. 5C). Similarly, *Slco1a6* encodes Oatp1a6, an organic anion transporter expressed predominantly in the kidney (Choudhuri et al., 2001) which our analysis shows is significantly upregulated in female mice. As in the collagen cases discussed above, the Wilcoxon rank-sum test returns an adjusted P-value of 1 for both of these genes and they were not discussed in the study at all. This could lead to a misunderstanding of the role of EGF signaling and this ion transporter in male-female differences in renal physiology.

Qian *et al*. showed that *ZEB1* is required for pathogenic Th1 and Th17 differentiation in CD4+ T cells, and that *ZEB1* deletion protects against experimental autoimmune encephalomyelitis, a mouse model of multiple sclerosis (Qian et al., 2021). To test whether the statistical pattern described above is recapitulated in these data, we applied the Wilcoxon rank-sum test to the human scRNA-seq data from this study. We found that *CXCL13*, a chemokine important for guiding naive B-2 B cells into lymphoid follicles (Owen et al., 2013), was downregulated in the *ZEB1* knockdown. This is difficult to explain under the canonical view that *CXCL13* is expressed by follicular dendritic cells (Owen et al., 2013); however, Takagi et al., 2008 reported *CXCL13* expression in alloreactive human Th17 cells, and PD-1hiCXCR5⁻CD4⁺ T cells have been shown to secrete *CXCL13* to drive the formation of ectopic lymphoid-like structures at human inflammatory sites (Yoshitomi et al., 2018). *SOX4* is a key transcription factor for this production (Yoshitomi et al., 2018). The downregulation of *CXCL13* in the *ZEB1* knockdown is thus consistent with Qian et al.’s proposal that *ZEB1* drives Th17 differentiation, a connection those authors did not draw, and raises the possibility that *ZEB1* regulates ectopic lymphoid structure formation through *SOX4*-dependent *CXCL13* production in CD4⁺ T cells. As in the *COL1A1*, *COL3A1*, and *Egf* cases described above, however, the Wilcoxon rank-sum test returns an adjusted p-value of 1 for *CXCL13*. In other words, a test that is standard in the field assigns this gene no significance, a result that would lead to this potentially critical pathway being overlooked entirely.

## Discussion

Before the advent of scRNA-seq and related technologies, researchers could only measure transcriptional responses in terms of the change in the average or total level of gene expression in complex organisms and tissues (Gasch et al., 2000; Perou et al., 2000). While this work has of course been extremely important to our understanding of molecular biology, it also led to the implicit conceptual model that this average is a more-or-less effective summary of the gene expression distribution in the underlying population of cells. Single-cell approaches now allow us to characterize that distribution, but the primary focus of such studies is often not on the distributions themselves, but rather on the application of various transformations and dimensionality reduction techniques upstream of tasks like cell-type clustering and trajectory inference (Stuart et al., 2019; Trapnell et al., 2014). These transformations, particularly the almost universal application of log(CPM+1), tend to reduce variation in the population, and thus can mask some of the heterogeneity in the underlying data (Townes et al., 2019; Sparta et al., 2022; Sparta et al., 2024). While there has been some effort to fit the data to parametric models in both its untransformed and transformed state (Risso et al., 2018; Hafemeister and Satija, 2019), there has been relatively little detailed investigation of the shapes of these distributions or what those shapes might mean for the underlying biology.

In this work, we addressed that concern using a set of straightforward statistics. We found that many count distributions, particularly those for highly-expressed genes, show a highly right-skewed character with heavy tails, regardless of the experimental platform used to generate the data. A simple consequence of this fact is that the median, which is much less sensitive to the length of the tail of the distribution, is generally significantly less than the mean of the distribution for genes measured with single-cell technologies. This suggested both a simple visualization for this characteristic of the data, namely the SkewPlot (Fig. 1B), as well as the definition of the “weight” statistic to characterize the extent of this skewed and heavy-tailed behavior. Application of this statistic to a variety of null models indicated that the observed heavy-tailed distributions could not be explained by a variety of null models, including the underlying variation in the total expression level of the cells themselves (Fig. 2). Moreover, analysis of data from cell lines and cell types suggests that this heavy-tailed behavior is not a consequence of the underlying differences between cell identity in a heterogeneous population, but rather characterizes how genes are often expressed even in a population of cells of the same type (Fig. 3).

Perhaps more interesting, however, was our finding that *changes* in gene expression are often concentrated in the tails of these distributions. Data from a wide variety of perturbation studies, including changes based on diseases like cancer and infections, natural biological covariates like sex, and direct causal genetic perturbations showed that changes in gene expression are often concentrated in a subset of the population whose expression level changes dramatically (Figs. 4 and 5), rather than a wholesale movement of the entire population towards higher expression levels. This is particularly true of genes with moderate to high levels of changes in average expression. The fact that this observation holds across a wide variety of experimental platforms with different capture chemistries or even different fundamental measurement strategies (e.g. FISH vs, capture-and-sequence) suggests that this observation is not purely a consequence of the experimental approach that is being used. It is also important to note that *not every gene* shows a tail shift; we found some examples where the increase in expression level corresponds to a more classic “modal shift” rather than a tail shift, or a mix of both types of changes (Fig. S2-S4). This also strongly suggests that the tail shift observation is not a simple consequence of single-cell data. In other words, these techniques *can* measure modal shifts in the distribution, but most genes simply don’t seem to exhibit such a shift when they are upregulated. In other words, different genes appear to change in fundamentally different ways, and no single parametric family is likely to capture all of them. This suggests that approaches that let the model vary from gene to gene, or that avoid parametric assumptions entirely, may be better suited to detecting the full range of changes in these data.

We developed another simple statistic, which we term the “metaweight,” to characterize genes that likely respond to a perturbation via a significant tail shift by comparing the change in mean to the change in median between two conditions. We found that most genes show a positive metaweight, corresponding to a larger change in mean expression compared to median expression, suggesting most genes respond to such perturbations through a tail shift. Interestingly, many simple tools for DE analysis in popular pipelines like Seurat use the Wilcoxon rank-sum test, which by its very nature is poorly suited to detecting such tail shifts. As such, traditional DE analysis might miss genes that show statistically significant increases in expression in the tails, leading researchers to miss potentially biologically or clinically important signals in their data (Fig. 5). Note that we are not suggesting that the metaweight replace more traditional DE analysis; calculation of P-values for this statistic entail extremely computationally expensive resampling techniques that are impractical to employ at a genome-wide scale. Rather, the strategy we employed in Fig. 5, namely flagging genes that have large metaweights but fail to reach statistical significance using standard DE approaches, could allow researchers to make their DE analysis more complete and biologically meaningful.

While our findings clearly have practical consequences for the analysis of scRNA-seq data, the primary implications here are for our underlying conceptual understanding of gene regulation. As mentioned above, the implicit idea behind bulk measurements of expression levels is that the average represents a fairly meaningful summary of the underlying distribution in the population. For highly skewed and heavy-tailed distributions like those described here, however, the mean is not necessarily a great summary of the distribution itself, since many cells will express the gene at much, much higher levels than the average. This should influence the mental model that we have for both gene regulation, particularly how upregulation of a gene actually manifests in the population. It is currently mechanistically unclear exactly what aspects of gene expression itself generate these kinds of distributions. Stumpf and co-workers argued that a combination of the standard telegraph model of gene expression with “extrinsic” variation in the parameters of that model between cells in the population could generate heavy-tailed expression distributions (Ham et al., 2020). It is unclear, however, whether such a model could capture the breadth of shapes of the distributions that exist in these data or the specific changes that occur when genes are upregulated. It is also unclear why these heavy-tailed distributions are so common, given that more classic-looking distributions are clearly possible at the single cell level (Fig. S2). Understanding the origin and consequences of these distributions for biological systems thus represents a major challenge for future work in single-cell biology.

## Methods

### Datasets

All of the data we analyzed was obtained from publicly available repositories, primarily GEO, with one dataset obtained from Zenodo. We identified candidate datasets by searching PubMed and the Gene Expression Omnibus (GEO). We included a dataset if 1) a pairwise comparison between two discrete conditions could be defined from the available samples, 2) the article’s associated data was available, and 3) each sample could be unambiguously matched to its condition using the repository metadata. Datasets that failed any of these criteria were excluded. We also considered the number of cells available in each sample. Liu et al. (2023) found that scRNA-seq data need 2,000 or more cells in a cluster to identify the majority of genes with modest differences in expression that would be identified by a bulk RNA-seq analysis. We therefore generally aimed for approximately 10,000 cells per sample after quality control, and retained at least 2,000 cells per condition in every comparison except the ZEB1 knockdown dataset, in which isolating the day-5 cells left 1,852 siZEB1 cells (Table S2). The final collection includes both mouse and human data generated on a range of single-cell platforms: droplet-based scRNA-seq (10x Chromium 3’ v2, v3 and v3.1, and 5’ v1), single-nucleus multiome data (10x Chromium Multiome), split-pool combinatorial barcoding (Parse Evercode), microwell-based capture (BD Rhapsody), and imaging-based spatial transcriptomics (MERFISH). For multiplexed datasets, we used the sample tags, hashtag oligonucleotides or split-pool sample barcodes reported by the original authors to isolate the two samples being compared. Table S2 summarizes each of these datasets, including the name we use for each dataset, the organism and biological material, the assay, the biological comparison, how the samples were multiplexed, the accession, the number of cells in each condition, and the associated citation. To characterize skewness within single samples, we also analyzed three samples without a biological comparison, generated on the 10x, BD Rhapsody and MERFISH platforms (Table S2). The Vizgen corporation has made image data from its MERFISH experiments on mouse brain slices freely available; the count matrix for one of these slices was obtained through image analysis and kindly provided by Zach Hemminger and Roy Wollman.

### Pre-processing and quality control

For each scRNA-seq dataset, we performed quality control filtering based on the standard practice in the field (Luecken and Theis, 2019; Wolf et al., 2018). Because the shapes of these distributions differ between samples, even within a single experiment, we set the thresholds separately. For each sample, we inspected the distributions of three quality control metrics: 1) the number of genes detected per cell, 2) the total UMI count per cell, and 3) the percentage of counts per cell derived from mitochondrial genes. We used scatter plots with histograms to visualize the joint and individual distributions of these metrics, and used these plots to manually set a lower and an upper threshold on the number of genes and the number of UMI counts per cell, and an upper threshold on the mitochondrial percentage. The lower thresholds remove empty droplets and low-quality cells, the mitochondrial threshold removes dead cells, and the upper thresholds on genes and UMI counts remove potential doublets. The thresholds applied to every sample are listed in Table S3. For the kidney sex comparison (Xiong et al., 2023), the matrices provided by the original authors had already been quality-control filtered, and we applied our thresholds to these matrices as an additional conservative step.

Three datasets required an additional step before filtering (Table S3). In the ZEB1 knockdown dataset, each sample contains cells collected on day 1 and day 5 of Th17 differentiation, labeled with hashtag oligonucleotides by the original authors (Qian et al., 2021). To isolate the day-5 cells, we calculated, for each cell barcode, the ratio of its day-5 to its day-1 hashtag counts, and retained cells with a ratio of 5 or greater. In other words, a cell was assigned to day 5 only if it carried at least five times as many day-5 as day-1 hashtag counts. In the Parse lung tumor dataset (Patnaik, 2025), the K1 and K6 samples contain 133,849 and 84,677 cells, respectively, and we randomly downsampled each sample to 20,000 cells. In the CRISPRa dataset (Pulecio et al., 2026), we randomly downsampled GSM8817947 to 25,978 cells, so that the two samples being compared contained comparable numbers of cells. In each case, quality control filtering was performed after this step.

Unless otherwise noted, all analyses of skewness, all randomizations and all statistical tests described below were performed on the raw UMI counts after quality control, without normalization or any other transformation.

### Weight calculations and histograms

For each gene in each sample, we calculated the “weight” as the difference between the mean and the median of the gene’s count distribution across all cells in that sample (mean − median). A positive weight corresponds to a right-skewed distribution, and the magnitude of the weight reflects how far the outlier cells pull the mean away from the median. Histograms were generated using the displot function in seaborn (Waskom, 2021), with the number of bins set to N^0.5^, where N is the number of cells in the sample.

### Null models for skewness

We used three randomization procedures to generate null distributions for the weight. Each procedure preserves a different property of the original data, and so tests a different explanation for the skewness we observe.

#### Within-gene randomization

For each gene, we summed the counts across all cells in the sample, as in a pseudo-bulk measurement, and then assigned each of these counts to a cell chosen with uniform probability until all of the counts had been redistributed. By definition, this preserves the total number of counts for the gene, but removes any bias for particular cells to express that gene at a higher level. We calculated the weight of the resulting randomized distribution, and repeated this procedure 20,000 times for each gene. The p-value for each gene is the number of randomizations that produced a weight as large as or larger than the observed weight, divided by 20,000.

#### Within-cell randomization

To test whether the skewness we observe is due to differences in total counts between cells, we removed the gene identity from every count within each cell and reassigned each count to a gene chosen at random from all of the genes in the dataset. By definition, this will preserve the total number of counts within each cell in the dataset, but will remove any other sources of bias in gene expression levels. We repeated this randomization 20,000 times, calculated the weight of every gene after each randomization, and combined all of the resulting values into a single null distribution of weights.

#### Sparse within-cell randomization

The within-cell randomization distributes the counts in each cell across every gene in the dataset, even though any given cell expresses only a small fraction of those genes. We thus performed a more stringent version of this test, in which each count in a cell was reassigned only to one of the genes that had a non-zero count in that cell in the original data. In other words, the counts in each cell are spread over fewer genes, so a cell with a high total count is more likely to assign many of its counts to the same gene. This increases the chance of generating outliers in any given count distribution, while still preserving the total counts in each cell. As above, we performed 20,000 randomizations, calculated the weight of every gene after each one, and combined the resulting values into a single null distribution.

### Resampling tests and confidence intervals

To test whether a statistic (the mean, median or weight) differed between two conditions, we used a straightforward nonparametric test based on the null hypothesis that there is no difference between the control and treatment groups. We first pooled the cells from the two samples into a single combined sample. We then drew a new “control” group and a new “treatment” group from this combined sample, with replacement, each with the same number of cells as the corresponding original sample, and calculated the difference in the statistic between these two simulated groups. This was repeated 10,000,000 times. The p-value is the number of simulations producing a difference as extreme as or more extreme than the observed difference, divided by the number of simulations.

We also calculated 99.9% bootstrap confidence intervals for the weight, the change in weight (Δweight), the change in the mean (Δmean), the change in the median (Δmedian) and the change in metaweight (Δmetaweight, defined below). For the weight of a single gene, we resampled the cells in the sample with replacement and calculated the weight of each resampled dataset. For changes between conditions, we resampled the control and treatment samples independently, each with replacement, and calculated the difference in the statistic between the two resampled groups. Each of these procedures was repeated 20,000 times. The confidence interval was calculated as (2Δ_obs_ − Δ_U_, 2Δ_obs_ − Δ_L_), where Δ_obs_ is the observed value, and Δ_L_ and Δ_U_ are the 0.05th and 99.95th percentiles of the bootstrap distribution of simulated summary measures, respectively.

### Comparing changes in the mean and the median

We next asked whether, across genes with large changes in expression, the change in the mean was systematically larger than the change in the median. For each gene identified as differentially expressed by the Wilcoxon rank-sum test (below) with |Δmean| > 1, we calculated the “metaweight” as |Δmean| − |Δmedian|. The metaweight is positive when the mean changes more than the median, that is, when the change in expression is concentrated in the tail of the distribution. To determine whether the observed median metaweight could arise by chance, we simulated a null hypothesis in which the size of each change is independent of the measure of centrality used to calculate it. In other words, under this null, |Δmean| is equally likely to be larger or smaller than |Δmedian| for every gene. In each simulation, we multiplied the metaweight of every gene by either +1 or −1, chosen with equal probability, and calculated the median metaweight across all genes. Multiplying by −1 is equivalent to swapping |Δmean| and |Δmedian| for that gene (Figs. S5 and S7). We repeated this 10,000,000 times for each dataset, and the p-value is the number of simulations producing a median metaweight as large as or larger than the observed median metaweight, divided by the number of simulations.

### Differential expression and putative false negatives

We performed the Wilcoxon rank-sum test (Wilcoxon, 1945; Mann and Whitney, 1947) on the raw counts using the FindMarkers function in Seurat (Hao et al., 2024), with slot = “counts” and test.use = “wilcox”. For downstream analyses, we retained genes with a Bonferroni-adjusted p-value below 0.05.

To identify genes with shifts in the tail that the Wilcoxon rank-sum test failed to detect, we examined genes with an adjusted p-value above 0.7. For these genes, we plotted the change in mean for each gene against its adjusted p-value. Genes with relatively large values despite a non-significant adjusted p-value were flagged as putative false negatives, since a large value is consistent with a shift in the tail that the Wilcoxon rank-sum test may fail to detect.

### Visualization and software

The UMAP plots in Fig. 3 were generated following the standard Seurat clustering workflow (Hao et al., 2024). Briefly, raw count matrices were loaded into Seurat, normalized using NormalizeData, and variable features were identified with FindVariableFeatures. The data were then scaled with ScaleData, followed by principal component analysis with RunPCA. Neighbors were identified with FindNeighbors, clusters were assigned with FindClusters, and UMAP dimensionality reduction (McInnes et al., 2018) was performed with RunUMAP and visualized with DimPlot. All randomizations and resampling tests were implemented in Python using NumPy (Harris et al., 2020) and pandas (McKinney, 2010), and were run on the UCLA Hoffman2 high-performance computing cluster. Plots were generated using the matplotlib (Hunter, 2007) and seaborn (Waskom, 2021) packages in Python.

## References

1. 10x Genomics dataset listings for Flex samples multiplexed with 4 probe barcodes (10xgenomics.com/datasets).

10x Genomics, 10k 1:1 Mixture of Raji and Jurkat Cells Multiplexed, 2 CMOs. Single Cell Gene Expression dataset by Cell Ranger v6.0.0 (2021). Available at: https://www.10xgenomics.com/datasets/10-k-1-1-mixture-of-raji-and-jurkat-cells-multiplexed-2-cm-os-3-1-standard-6-0-0 [Accessed November 27, 2026].

10x Genomics, 40k Mixture of Cells Dissociated from 4 Fixed Mouse Tissues using Manual Dissociation, Multiplexed Samples, 4 Probe Barcodes (Next GEM). Gene Expression Flex dataset by Cell Ranger v7.1.0 (2022). Available at: https://www.10xgenomics.com/datasets/40k-mixture-of-cells-dissociated-from-4-fixed-mouse-tissues-using-manual-dissociation-multiplexed-samples-4-probe-barcodes-1-standard [Accessed November 21, 2026].

4. Bourgot, I., Primac, I., Louis, T., Noël, A., and Maquoi, E. (2020). Reciprocal interplay between fibrillar collagens and collagen-binding integrins: implications in cancer progression and metastasis. Front. Oncol. 10, 1488. 10.3389/fonc.2020.01488

5. Brennecke, P., et al. (2013). Accounting for technical noise in single-cell RNA-seq experiments. Nat. Methods 10, 1093–1095. 10.1038/nmeth.2645

6. Butler, A., Hoffman, P., Smibert, P., Papalexi, E., and Satija, R. (2018). Integrating single-cell transcriptomic data across different conditions, technologies, and species. Nat. Biotechnol. 36, 411–420. 10.1038/nbt.4096

7. Chen, K. H., Boettiger, A. N., Moffitt, J. R., Wang, S., & Zhuang, X. (2015). Spatially resolved, highly multiplexed RNA profiling in single cells. Science, 348(6233), aaa6090. 10.1126/science.aaa6090

8. Choudhuri S, Ogura K, Klaassen CD. Cloning, expression, and ontogeny of mouse organic anion-transporting polypeptide-5, a kidney-specific organic anion transporter. Biochem Biophys Res Commun. 2001 Jan 12;280(1):92–8. doi: 10.1006/bbrc.2000.4072. Erratum in: Biochem Biophys Res Commun 2001 Feb 23;281(2):610. PMID: 11162483.

9. Clough, E., et al. (2024). NCBI GEO: archive for gene expression and epigenomics data sets: 23-year update. Nucleic Acids Res. 52, D138–D144. 10.1093/nar/gkad965

10. Colino-Sanguino, Y., et al. (2024). Performance comparison of high throughput single-cell RNA-Seq platforms in complex tissues. Heliyon 10, e37185. 10.1016/j.heliyon.2024.e37185

11. Crowell, H.L., et al. (2020). muscat detects subpopulation-specific state transitions from multi-sample multi-condition single-cell transcriptomics data. Nat. Commun. 11, 6077. 10.1038/s41467-020-19894-4

12. Ding, J., Condon, A., and Shah, S.P. (2018). Interpretable dimensionality reduction of single cell transcriptome data with deep generative models. Nat. Commun. 9, 2002. 10.1038/s41467-018-04368-5

13. Eden, E., Navon, R., Steinfeld, I., Lipson, D., and Yakhini, Z. (2009). GOrilla: a tool for discovery and visualization of enriched GO terms in ranked gene lists. BMC Bioinformatics 10, 48. 10.1186/1471-2105-10-48

14. Eraslan, G., Simon, L.M., Mircea, M., Mueller, N.S., and Theis, F.J. (2019). Single-cell RNA-seq denoising using a deep count autoencoder. Nat. Commun. 10, 390. 10.1038/s41467-018-07931-2

15. Esfandyari, D., Idrissou, B.M.G., Hennis, K., et al. (2022). MicroRNA-365 regulates human cardiac action potential duration. Nat. Commun. 13, 220. 10.1038/s41467-021-27856-7

16. Evans T, Rosenthal ET, Youngblom J, Distel D, Hunt T. Cyclin: a protein specified by maternal mRNA in sea urchin eggs that is destroyed at each cleavage division. Cell. 1983 Jun;33(2):389–96. doi: 10.1016/0092-8674(83)90420-8. PMID: 6134587.

17. Finak, G., et al. (2015). MAST: a flexible statistical framework for assessing transcriptional changes and characterizing heterogeneity in single-cell RNA sequencing data. Genome Biol. 16, 278. 10.1186/s13059-015-0844-5

18. Gasch, A.P., et al. (2000). Genomic expression programs in the response of yeast cells to environmental changes. Mol. Biol. Cell 11, 4241–4257. 10.1091/mbc.11.12.4241

19. Gassmann, M., Stawarski, M., Antonarakis, S. E., & Bettler, B. (2025). Genetic implication of GABAB receptors in the etiology of neurological and psychiatric disorders. Frontiers in Pharmacology, 16, 1634128. 10.3389/fphar.2025.1634128

20. Golub, T.R., et al. (1999). Molecular classification of cancer: class discovery and class prediction by gene expression monitoring. Science 286, 531–537. 10.1126/science.286.5439.531

21. Hafemeister, C., and Satija, R. (2019). Normalization and variance stabilization of single-cell RNA-seq data using regularized negative binomial regression. Genome Biol. 20, 296. 10.1186/s13059-019-1874-1

22. Ham, L., Brackston, R.D., and Stumpf, M.P.H. (2020). Extrinsic noise and heavy-tailed laws in gene expression. Phys. Rev. Lett. 124, 108101. 10.1103/PhysRevLett.124.108101

23. Hao Y, et al. (2024) Dictionary learning for integrative, multimodal and scalable single-cell analysis. Nature Biotechnology 42:293–304. doi:10.1038/s41587-023-01767-y.

24. Harris CR, et al. (2020) Array programming with NumPy. Nature 585:357–362. doi:10.1038/s41586-020-2649-2.

25. Hashimoto, K., Uchikawa, R., Tegoshi, T., Takeda, K., Yamada, M., & Arizono, N. (2010). Immunity-mediated regulation of fecundity in the nematode Heligmosomoides polygyrus – the potential role of mast cells. Parasitology, 137(5), 881–887. 10.1017/S0031182009991673

26. Hunter JD (2007) Matplotlib: A 2D graphics environment. Computing in Science & Engineering 9(3):90–95. doi:10.1109/MCSE.2007.55.

27. Imoto, Y., et al. (2022). Resolution of the curse of dimensionality in single-cell RNA sequencing data analysis. Life Sci. Alliance 5, e202201591. 10.26508/lsa.202201591

28. Islam, S., et al. (2014). Quantitative single-cell RNA-seq with unique molecular identifiers. Nat. Methods 11, 163–166. 10.1038/nmeth.2772

29. Jacob, F., and Monod, J. (1961). Genetic regulatory mechanisms in the synthesis of proteins. J. Mol. Biol. 3, 318–356. 10.1016/S0022-2836(61)80072-7

30. Janesick, A., et al. (2023). High resolution mapping of the tumor microenvironment using integrated single-cell, spatial and in situ analysis. Nat. Commun. 14, 8353. 10.1038/s41467-023-43458-x

31. Jiang, R., Sun, T., Song, D., and Li, J.J. (2022). Statistics or biology: the zero-inflation controversy about scRNA-seq data. Genome Biol. 23, 31. 10.1186/s13059-022-02601-5

32. Kanehisa, M., and Goto, S. (2000). KEGG: Kyoto Encyclopedia of Genes and Genomes. Nucleic Acids Res. 28, 27–30. 10.1093/nar/28.1.27

33. Kefalov, V.J. (2012). Rod and cone visual pigments and phototransduction through pharmacological, genetic, and physiological approaches. J. Biol. Chem. 287, 1635–1641. 10.1074/jbc.R111.303008

34. Kim, J.K., and Marioni, J.C. (2013). Inferring the kinetics of stochastic gene expression from single-cell RNA-sequencing data. Genome Biol. 14, R7. 10.1186/gb-2013-14-1-r7

35. Kivioja, T., Vähärautio, A., Karlsson, K., Bonke, M., Enge, M., Linnarsson, S., and Taipale, J. (2012). Counting absolute numbers of molecules using unique molecular identifiers. Nat. Methods 9, 72–74. 10.1038/nmeth.1778

36. Klein, A.M., et al. (2015). Droplet barcoding for single-cell transcriptomics applied to embryonic stem cells. Cell 161, 1187–1201. 10.1016/j.cell.2015.04.044

37. Lefrançais, E., Duval, A., Mirey, E., Roga, S., Espinosa, E., Cayrol, C., & Girard, J.-P. (2014). Central domain of IL-33 is cleaved by mast cell proteases for potent activation of group-2 innate lymphoid cells. Proceedings of the National Academy of Sciences, 111(43), 15502–15507. 10.1073/pnas.1410700111

38. Li, H.-S., Ou-Yang, L., Zhu, Y., Yan, H., and Zhang, X.-F. (2022). scDEA: differential expression analysis in single-cell RNA-sequencing data via ensemble learning. Brief. Bioinform. 23, bbab402. 10.1093/bib/bbab402

39. Littman, R., Hemminger, Z., Foreman, R., Arneson, D., Zhang, G., Gómez-Pinilla, F., Yang, X., & Wollman, R. (2021). Joint cell segmentation and cell type annotation for spatial transcriptomics. Molecular Systems Biology, 17, e10108. 10.15252/msb.202010108

40. Liu Y, Huang J, Pandey R, et al. (2023) Robustness of single-cell RNA-seq for identifying differentially expressed genes. BMC Genomics 24:371. doi:10.1186/s12864-023-09487-y.

41. Luecken MD, Theis FJ (2019) Current best practices in single-cell RNA-seq analysis: a tutorial. Molecular Systems Biology 15:e8746. doi:10.15252/msb.20188746.

42. Macosko, E.Z., et al. (2015). Highly parallel genome-wide expression profiling of individual cells using nanoliter droplets. Cell 161, 1202–1214. 10.1016/j.cell.2015.05.002

43. Magen, A., Hamon, P., Fiaschi, N., et al. (2023). Intratumoral dendritic cell–CD4+ T helper cell niches enable CD8+ T cell differentiation following PD-1 blockade in hepatocellular carcinoma. Nat. Med. 29, 1389–1399. 10.1038/s41591-023-02345-0

44. Mair, F., Erickson, J. R., Voillet, V., Simoni, Y., Bi, T., Tyznik, A. J., Martin, J., Gottardo, R., Newell, E. W., & Prlic, M. (2020). A targeted multi-omic analysis approach measures protein expression and low-abundance transcripts on the single-cell level. Cell Reports, 31(1), 107499. 10.1016/j.celrep.2020.03.063

45. Mann HB, Whitney DR (1947) On a test of whether one of two random variables is stochastically larger than the other. Annals of Mathematical Statistics 18:50–60. doi:10.1214/aoms/1177730491.

46. Marco Salas, S., et al. (2025). Optimizing Xenium In Situ data utility by quality assessment and best-practice analysis workflows. Nat. Methods 22, 813–823. 10.1038/s41592-025-02617-2

47. McInnes L, Healy J, Melville J (2018) UMAP: Uniform Manifold Approximation and Projection for dimension reduction. arXiv:1802.03426.

48. McKinney W (2010) Data structures for statistical computing in Python. Proceedings of the 9th Python in Science Conference, 56–61. doi:10.25080/Majora-92bf1922-00a.

49. Menon, M., Mohammadi, S., Davila-Velderrain, J., et al. (2019). Single-cell transcriptomic atlas of the human retina identifies cell types associated with age-related macular degeneration. Nat. Commun. 10, 4902. 10.1038/s41467-019-12780-8

50. Mi, H., Muruganujan, A., Casagrande, J.T., and Thomas, P.D. (2013). Large-scale gene function analysis with the PANTHER classification system. Nat. Protoc. 8, 1551–1566. 10.1038/nprot.2013.092

51. Motokura, T., Bloom, T., Kim, H. et al. A novel cyclin encoded by a bcl1-linked candidate oncogene. Nature 350, 512–515 (1991). 10.1038/350512a0

52. Owen JA, Punt J, Stranford SA. Kuby Immunology (W. H. Freeman and Company, New York, ed. 7, 2013), pp. 269–279.

53. Patnaik SK (2025) Gene expression profile at single cell level of mouse lung cancer cell-line tumors grown subcutaneously in adult male C57BL/6 mice with and without high-fat diet-induced obesity. Gene Expression Omnibus, GSE280717.

54. Peccoud, J., and Ycart, B. (1995). Markovian modeling of gene-product synthesis. Theor. Popul. Biol. 48, 222–234. 10.1006/tpbi.1995.1027

55. Perou, C.M., et al. (2000). Molecular portraits of human breast tumours. Nature 406, 747–752. 10.1038/35021093

56. Pierson, E., and Yau, C. (2015). ZIFA: Dimensionality reduction for zero-inflated single-cell gene expression analysis. Genome Biol. 16, 241. 10.1186/s13059-015-0805-z

57. Pulecio J, et al. (2026) Functional chromatin signatures premark future lineage-specific enhancers. Cell Genomics 6(5):101189. doi:10.1016/j.xgen.2026.101189.

58. Qian Y, et al. (2021) ZEB1 promotes pathogenic Th1 and Th17 cell differentiation in multiple sclerosis. Cell Reports 36(8):109602. doi:10.1016/j.celrep.2021.109602.

59. Risso, D., Perraudeau, F., Gribkova, S., Dudoit, S., and Vert, J.-P. (2018). A general and flexible method for signal extraction from single-cell RNA-seq data. Nat. Commun. 9, 284. 10.1038/s41467-017-02554-5

60. Rosenberg, A.B., et al. (2018). Single-cell profiling of the developing mouse brain and spinal cord with split-pool barcoding. Science 360, 176–182. 10.1126/science.aam8999

61. Shevade, K., et al. (2025). Simultaneous capture of single cell RNA-seq, ATAC-seq, and CRISPR perturbation enables multiomic screens to identify gene regulatory relationships. Cell Rep. Methods 5, 101222. 10.1016/j.crmeth.2025.101222

62. Sinha, S. (2006). Evidence for power-law tail of the wealth distribution in India. Physica A 359, 555–562. 10.1016/j.physa.2005.02.092

63. Skopek, R., Palusińska, M., Kaczor-Keller, K., Pingwara, R., Papierniak-Wyglądała, A., Schenk, T., Lewicki, S., Zelent, A., & Szymański, Ł. (2023). Choosing the right cell line for acute myeloid leukemia (AML) research. International Journal of Molecular Sciences, 24(6), 5377. 10.3390/ijms24065377

64. Soneson, C., and Robinson, M.D. (2018). Bias, robustness and scalability in single-cell differential expression analysis. Nat. Methods 15, 255–261. 10.1038/nmeth.4612

65. Sparta, B., Hamilton, T., Hughes, S., and Deeds, E.J. (2022). A lack of distinct cell identities in single-cell measurements: revisiting Waddington’s landscape. bioRxiv. 10.1101/2022.06.03.494765

66. Sparta, B., Hamilton, T., Natesan, G., Aragones, S.D., and Deeds, E.J. (2024). Binomial models uncover biological variation during feature selection of droplet-based single-cell RNA sequencing. PLoS Comput. Biol. 20, e1012386. 10.1371/journal.pcbi.1012386

67. Squair, J.W., et al. (2021). Confronting false discoveries in single-cell differential expression. Nat. Commun. 12, 5692. 10.1038/s41467-021-25960-2

68. Stuart, T., et al. (2019). Comprehensive integration of single-cell data. Cell 177, 1888–1902.e21. 10.1016/j.cell.2019.05.031

69. Takagi R, Higashi T, Hashimoto K, Nakano K, Mizuno Y, Okazaki Y, Matsushita S. B cell chemoattractant CXCL13 is preferentially expressed by human Th17 cell clones. J Immunol. 2008 Jul 1;181(1):186–9. doi: 10.4049/jimmunol.181.1.186. PMID: 18566383.

70. Townes, F.W., Hicks, S.C., Aryee, M.J., and Irizarry, R.A. (2019). Feature selection and dimension reduction for single-cell RNA-Seq based on a multinomial model. Genome Biol. 20, 295. 10.1186/s13059-019-1861-6

71. Trapnell, C., et al. (2014). The dynamics and regulators of cell fate decisions are revealed by pseudotemporal ordering of single cells. Nat. Biotechnol. 32, 381–386. 10.1038/nbt.2859

72. Uzbekov R, Prigent C. A Journey through Time on the Discovery of Cell Cycle Regulation. Cells. 2022 Feb 17;11(4):704. doi: 10.3390/cells11040704. PMID: 35203358; PMCID: PMC8870340.

73. Van den Berge, K., et al. (2020). Trajectory-based differential expression analysis for single-cell sequencing data. Nat. Commun. 11, 1201. 10.1038/s41467-020-14766-3

74. Vermeulen K, Van Bockstaele DR, Berneman ZN. The cell cycle: a review of regulation, deregulation and therapeutic targets in cancer. Cell Prolif. 2003 Jun;36(3):131–49. doi: 10.1046/j.1365-2184.2003.00266.x. PMID: 12814430; PMCID: PMC6496723.

75. Vizgen. (2021, May). MERFISH Mouse Brain Receptor Map (Data Release V1.0) [Data set]. https://info.vizgen.com/mouse-brain-map

76. von Hippel, P. T. (2005). Mean, median, and skew: Correcting a textbook rule. Journal of Statistics Education 13(2).

77. Vu, T.N., et al. (2016). Beta-Poisson model for single-cell RNA-seq data analyses. Bioinformatics 32, 2128–2135. 10.1093/bioinformatics/btw202

78. Waskom ML (2021) seaborn: statistical data visualization. Journal of Open Source Software 6(60):3021. doi:10.21105/joss.03021.

79. Wei Yuhua, Wang Yufeng, Liu Nanbin, Qi Ran, Xu Yan, Li Kun, Feng Yu, Shi Baomin. (2022). A FAK Inhibitor Boosts Anti-PD1 Immunotherapy in a Hepatocellular Carcinoma Mouse Model. Frontiers in Pharmacology, 12, 820446. 10.3389/fphar.2021.820446

80. Wilcoxon F (1945) Individual comparisons by ranking methods. Biometrics Bulletin 1(6):80–83. doi:10.2307/3001968.

81. Wolf FA, Angerer P, Theis FJ (2018) SCANPY: large-scale single-cell gene expression data analysis. Genome Biology 19:15. doi:10.1186/s13059-017-1382-0.

82. Xia, C., Fan, J., Emanuel, G., Hao, J., and Zhuang, X. (2019). Spatial transcriptome profiling by MERFISH reveals subcellular RNA compartmentalization and cell cycle-dependent gene expression. Proc. Natl. Acad. Sci. USA 116, 19490–19499. 10.1073/pnas.1912459116

83. Xie, Y., et al. (2024). Comparative analysis of single-cell RNA sequencing methods with and without sample multiplexing. Int. J. Mol. Sci. 25, 3828. 10.3390/ijms25073828

84. Xiong L, et al. (2023) Direct androgen receptor control of sexually dimorphic gene expression in the mammalian kidney. Developmental Cell. doi:10.1016/j.devcel.2023.08.010.

85. Yang, B., Piedfort, O., Sanchez-Sanchez, G., et al. (2025). IL-4 induces CD22 expression to restrain the effector program of virtual memory T cells. Sci. Immunol. 10, eadk4841. 10.1126/sciimmunol.adk4841

86. Yoshitomi, H., Kobayashi, S., Miyagawa-Hayashino, A. et al. Human Sox4 facilitates the development of CXCL13-producing helper T cells in inflammatory environments. Nat Commun 9, 3762 (2018). 10.1038/s41467-018-06187-0

87. Zhang, Y., Lu, Y., Mai, L., et al. (2026). Dynamic heterogeneity towards drug resistance in AML cells is primarily driven by epigenomic mechanism unveiled by multi-omics analysis. J. Adv. Res. 80, 487–501. 10.1016/j.jare.2025.05.038

88. Zhang MZ, Sasaki K, Li Y, Li Z, Pan Y, Jin GN, Wang Y, Niu A, Wang S, Fan X, Chen JC, Borza C, Yang H, Pozzi A, Fogo AB, Harris RC. The Role of the EGF Receptor in Sex Differences in Kidney Injury. J Am Soc Nephrol. 2019 Sep;30(9):1659–1673. doi: 10.1681/ASN.2018121244. Epub 2019 Jul 10. PMID: 31292196; PMCID: PMC6727256.

89. Zhen, F., Zou, T., Wang, T., Zhou, Y., Dong, S., and Zhang, H. (2023). Rhodopsin-associated retinal dystrophy: Disease mechanisms and therapeutic strategies. Front. Neurosci. 17, 1132179. 10.3389/fnins.2023.1132179

90. Zheng, G.X.Y., et al. (2017). Massively parallel digital transcriptional profiling of single cells. Nat. Commun. 8, 14049. 10.1038/ncomms1404

