## Supplemental Figures for "The Biology is in the Tails: Skewness and Upregulation in Single-Cell Transcriptomics"

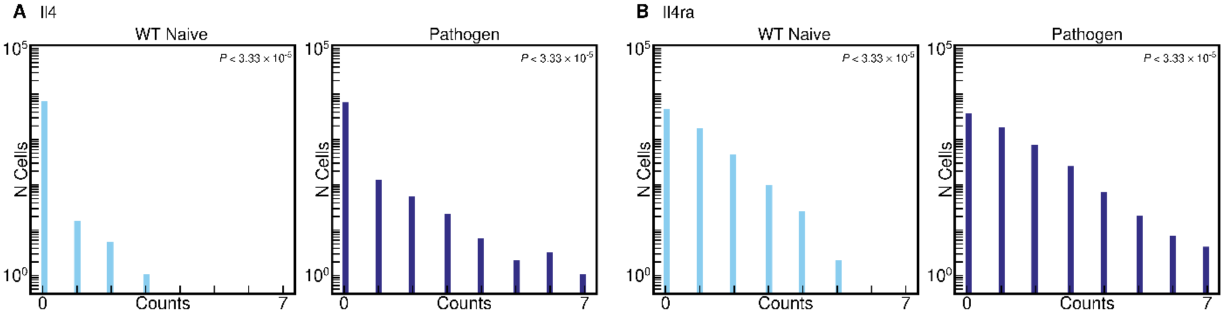


**Figure S1. *Il4* and *Il4ra* expression following helminth infection.** Each panel shows count histograms for one gene in two conditions. The horizontal axis shows transcript counts and the vertical axis shows the number of cells on a logarithmic scale. **A**. *Il4*. **B**. *Il4ra*. Counts were measured in murine splenic CD8+ T cells from control mice (WT Naive) and mice infected with Heligmosomoides polygyrus (Pathogen). The P value displayed above each histogram pair is from the metaweight test described in Methods.

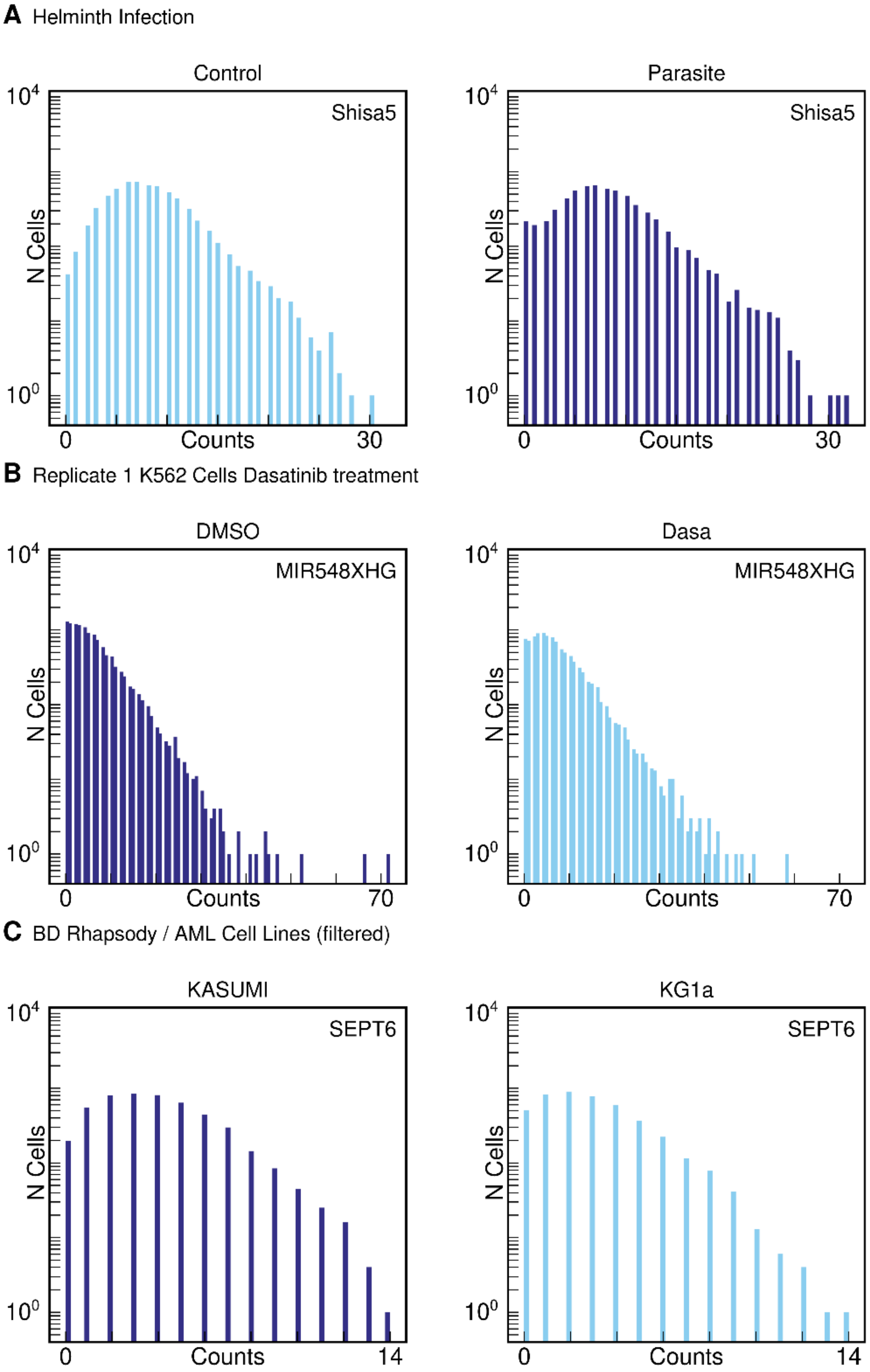


**Figure S2. Examples of predominantly modal expression shifts.** Each panel shows count histograms for one gene in two conditions. The horizontal axis shows transcript counts and the vertical axis shows the number of cells on a logarithmic scale. **A**. *Shisa5* in control and parasite-infected samples from the helminth-infection dataset. **B**. *Mir548xhg* in DMSO- and dasatinib-treated K562 cells, replicate 1. **C**. *Sept6* in the filtered BD Rhapsody AML cell-line comparison (KASUMI and KG1a). These examples illustrate changes in the main body or mode of the distribution, rather than a pronounced extension of the high-count tail.

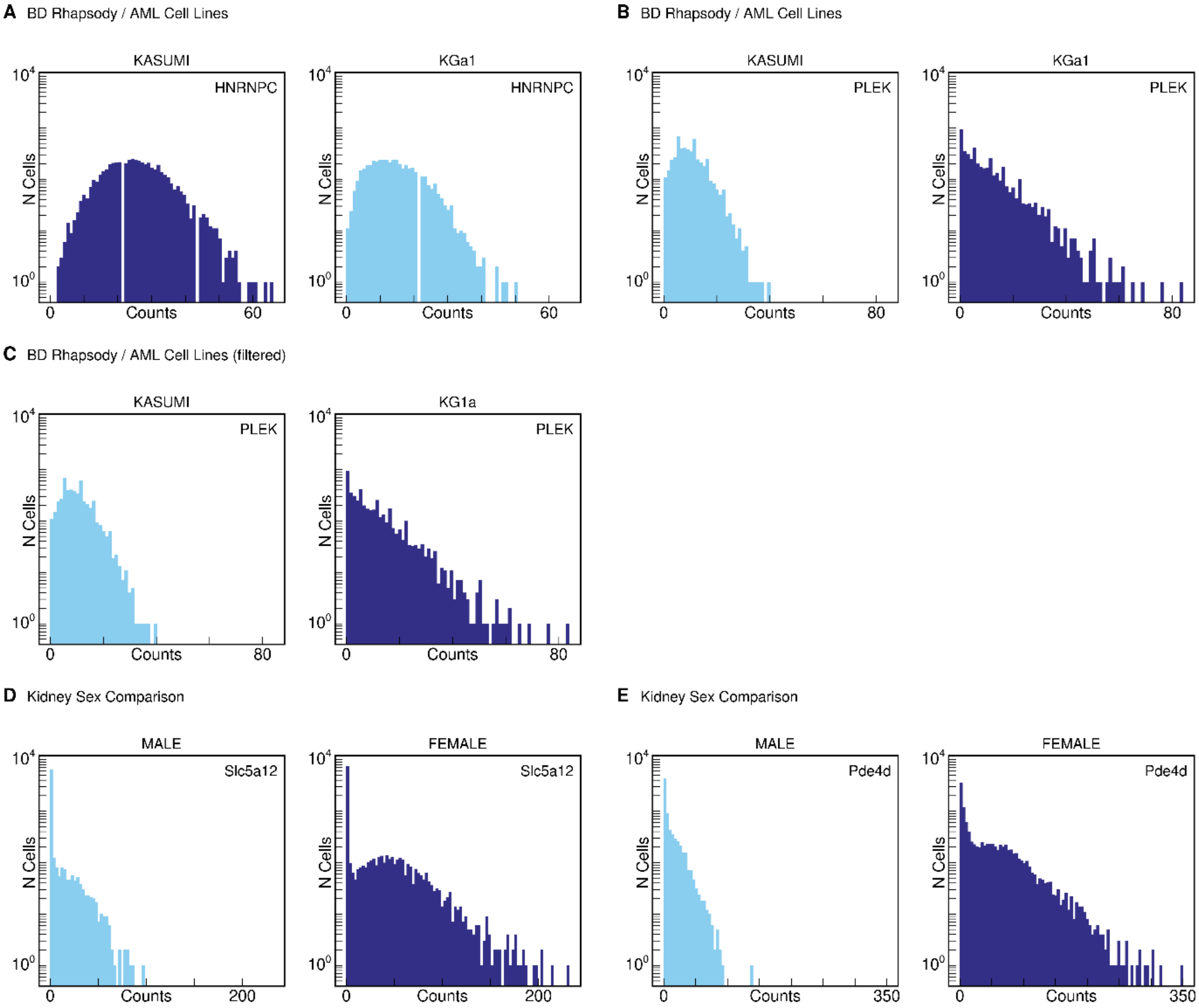


**Figure S3. Mixed modal and tail changes in AML cell lines and mouse kidney.** Each panel shows count histograms for one gene in two conditions. The horizontal axis shows transcript counts and the vertical axis shows the number of cells on a logarithmic scale. **A**. *Hnrnpc* in the BD Rhapsody AML cell-line comparison. **B**. *Plek* in the same comparison. **C**. *Plek* in the version labeled filtered. **D**. *Slc5a12* in male and female mouse kidney samples. **E**. *Pde4d* in the kidney comparison. AML panels compare KASUMI and KG1a cells; kidney panels compare nuclei from male and female mice. The panels illustrate distribution changes that are not captured by a simple tail-only description.

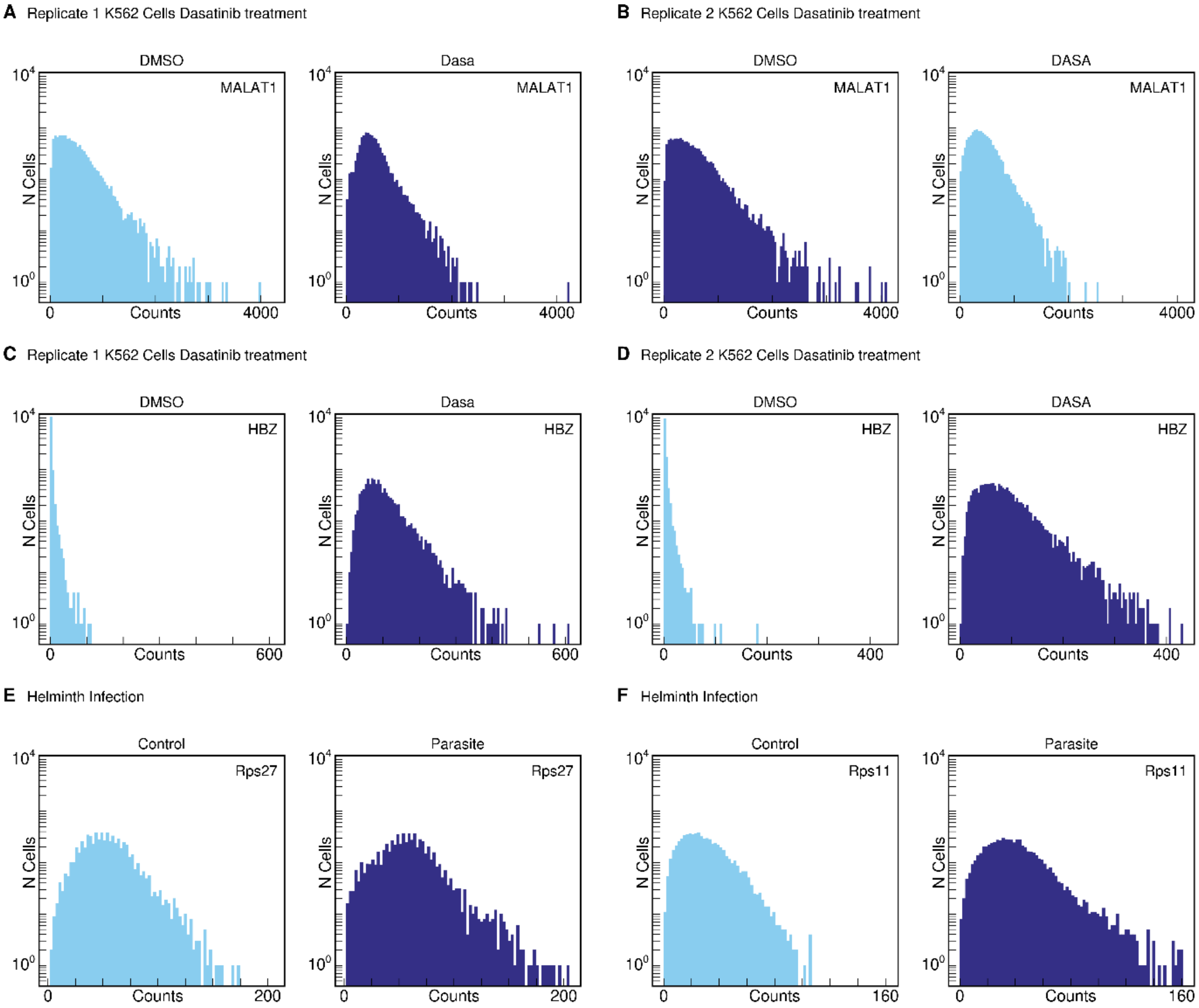


**Figure S4. Mixed expression-distribution changes after dasatinib treatment and helminth infection.** Each panel shows count histograms for one gene in two conditions. The horizontal axis shows transcript counts and the vertical axis shows the number of cells on a logarithmic scale. **A**, **B**. *Malat1* in DMSO- and dasatinib-treated K562 cells, replicates 1 and 2, respectively. **C**, **D**. *Hbz* in the same two replicates. **E**. *Rps27* in control and parasite-infected samples from the helminth-infection dataset. **F**. *Rps11* in the same infection comparison. The examples show changes in distribution shape involving the main body, the tail, or both.

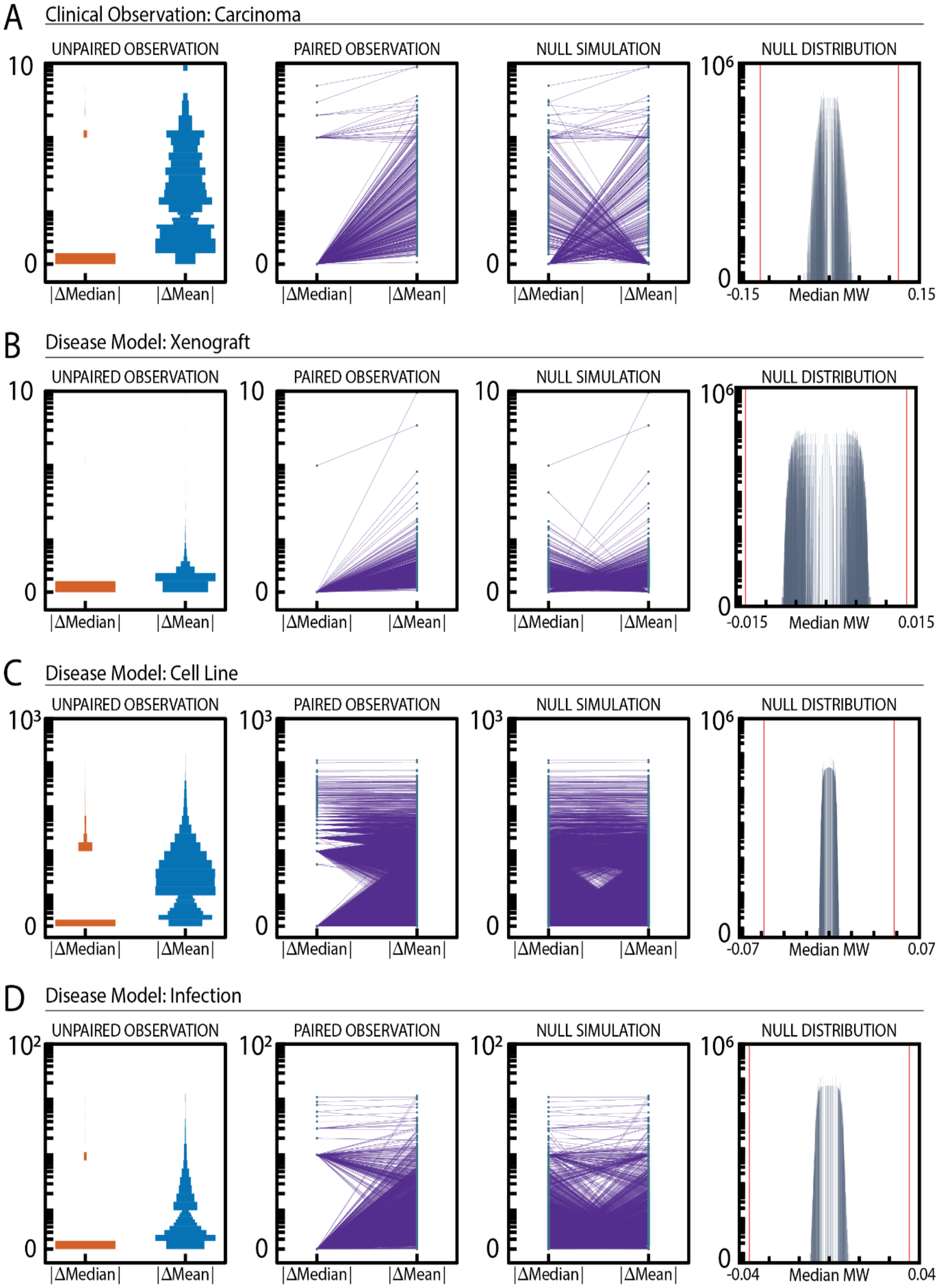


**Figure S5. Mean and median expression changes across eight comparisons.** Columns show unpaired observed absolute changes in median and mean, paired observations with one line per gene, a realization of the null simulation, and the null distribution of median metaweight. Note this includes all genes regardless of the change in mean. Metaweight is $|\Delta\text{mean}| - |\Delta\text{median}|$. The sign-flip null swaps the two absolute changes independently for each gene. Orange denotes $|\Delta\text{median}|$ and blue denotes $|\Delta\text{mean}|$ in the unpaired plots. **A**. Liver carcinoma. **B**. Lung tumor xenograft. **C**. AML cell lines. **D**. Helminth infection. Panels **E–H** continue on the following page.

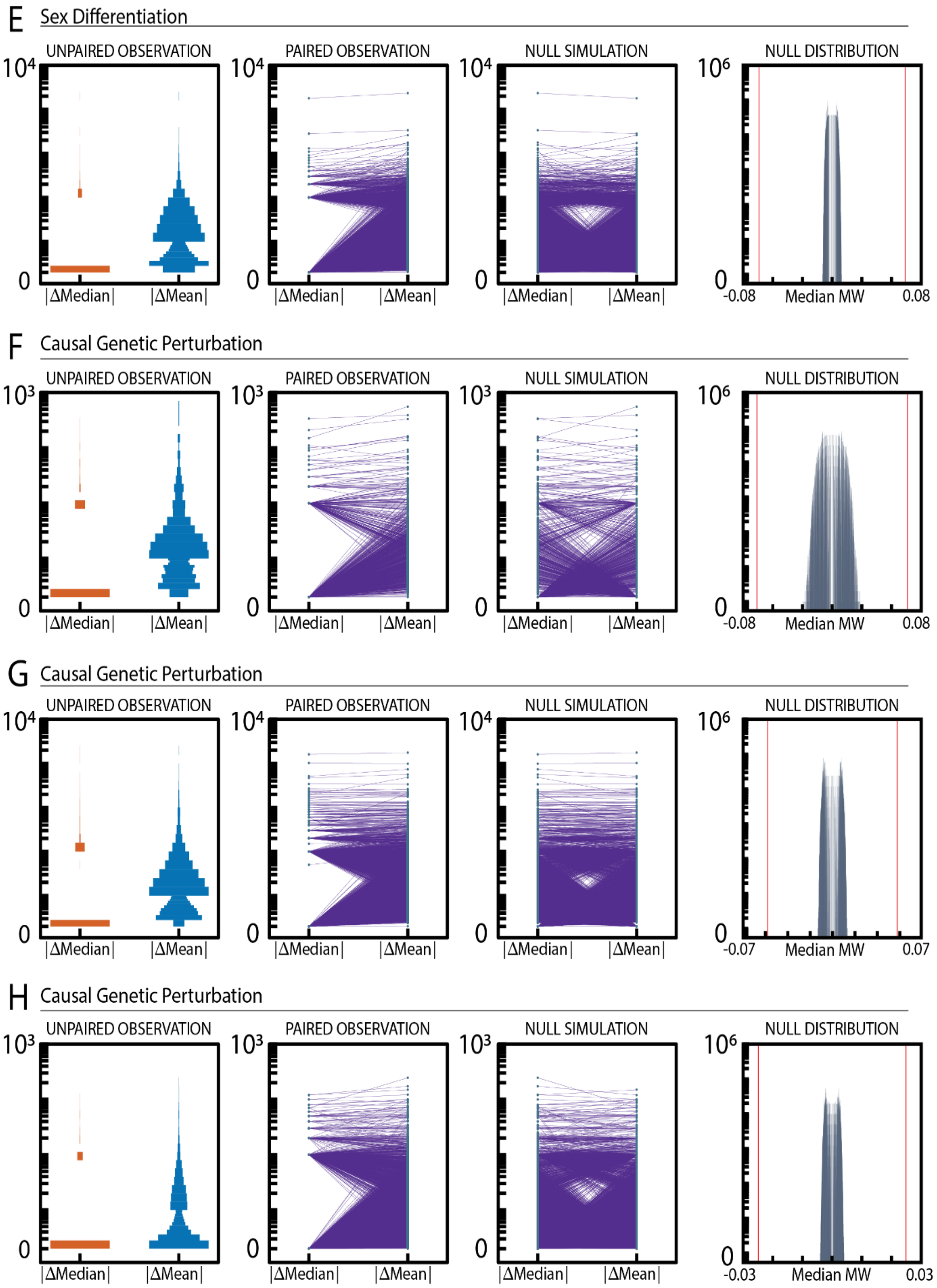


**Figure S5, continued. Panels E–H. E**. Mouse kidney sex comparison. **F**. *Mir-365* perturbation in cardiomyocytes. **G**. *Zeb1* knockdown in differentiating T cells. **H**. *Pdx1*-associated CRISPRa. Column definitions and the metaweight statistic are as described for panels **A–D**. Each comparison retains the same panel letter as main-text Figure 4.

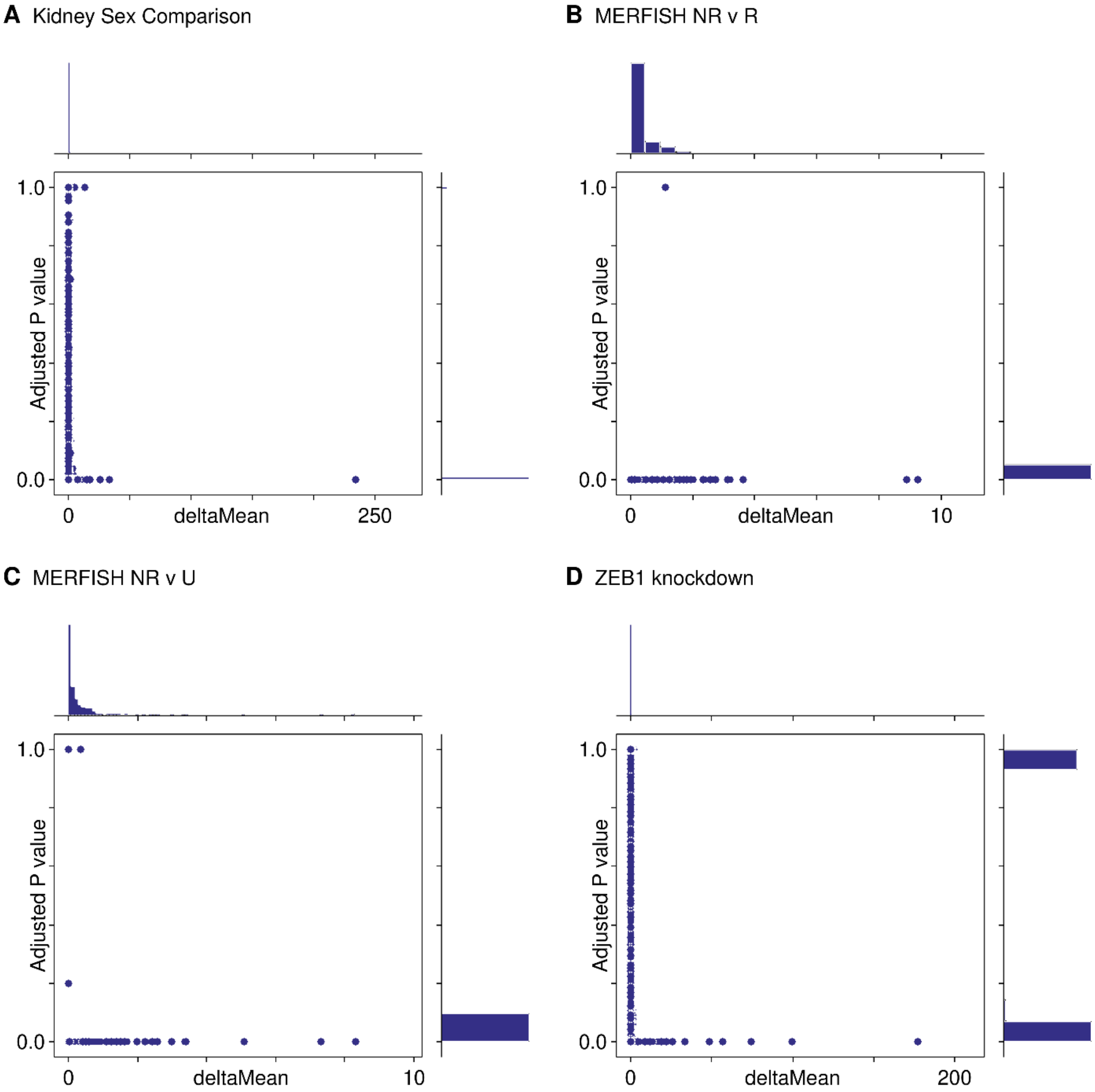


**Figure S6. Wilcoxon-adjusted P values versus changes in mean expression.** Each point represents a gene. The horizontal axis shows the change in mean expression (deltaMean), and the vertical axis shows the adjusted Wilcoxon P value on a linear scale from 0 to 1. Marginal histograms summarize the distributions of these two quantities. **A**. Mouse kidney sex comparison. **B**. Hepatocellular carcinoma MERFISH, non-responder versus responder (NR v R). **C**. MERFISH, non-responder versus untreated (NR v U). **D**. *Zeb1* knockdown. The plots allow genes with appreciable mean changes and nonsignificant adjusted P values to be identified.

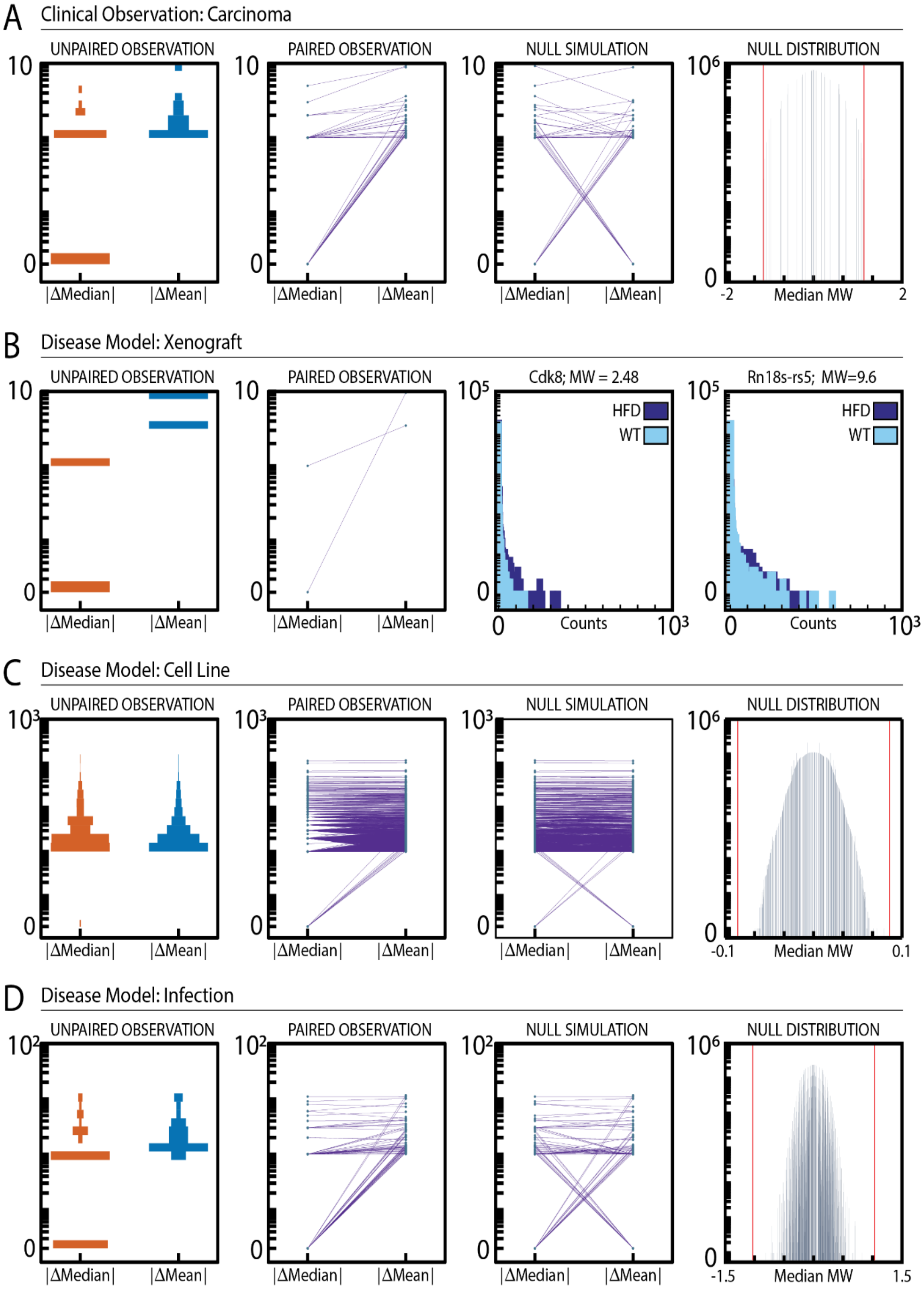


**Figure S7. Paired mean–median comparisons and the metaweight sign-flip null test.** Columns show unpaired observed absolute changes in median and mean, paired observations with one line per gene, a realization of the null simulation, and the null distribution of median metaweight. Metaweight is $|\Delta\text{mean}| - |\Delta\text{median}|$. The sign-flip null swaps the two absolute changes independently for each gene. Orange denotes $|\Delta\text{median}|$ and blue denotes $|\Delta\text{mean}|$ in the unpaired plots. Note this is just for genes with a change in mean greater than or equal to 1. **A**. Liver carcinoma. **B**. Lung tumor xenograft. **C**. AML cell lines. **D**. Helminth infection. In panel **B**, the two rightmost plots instead show example count histograms for *Cdk8* and *Rn18s-rs5* under high-fat diet (HFD) and control (WT) conditions; their metaweights are displayed above the plots. Panels **E–H** continue on the following page.

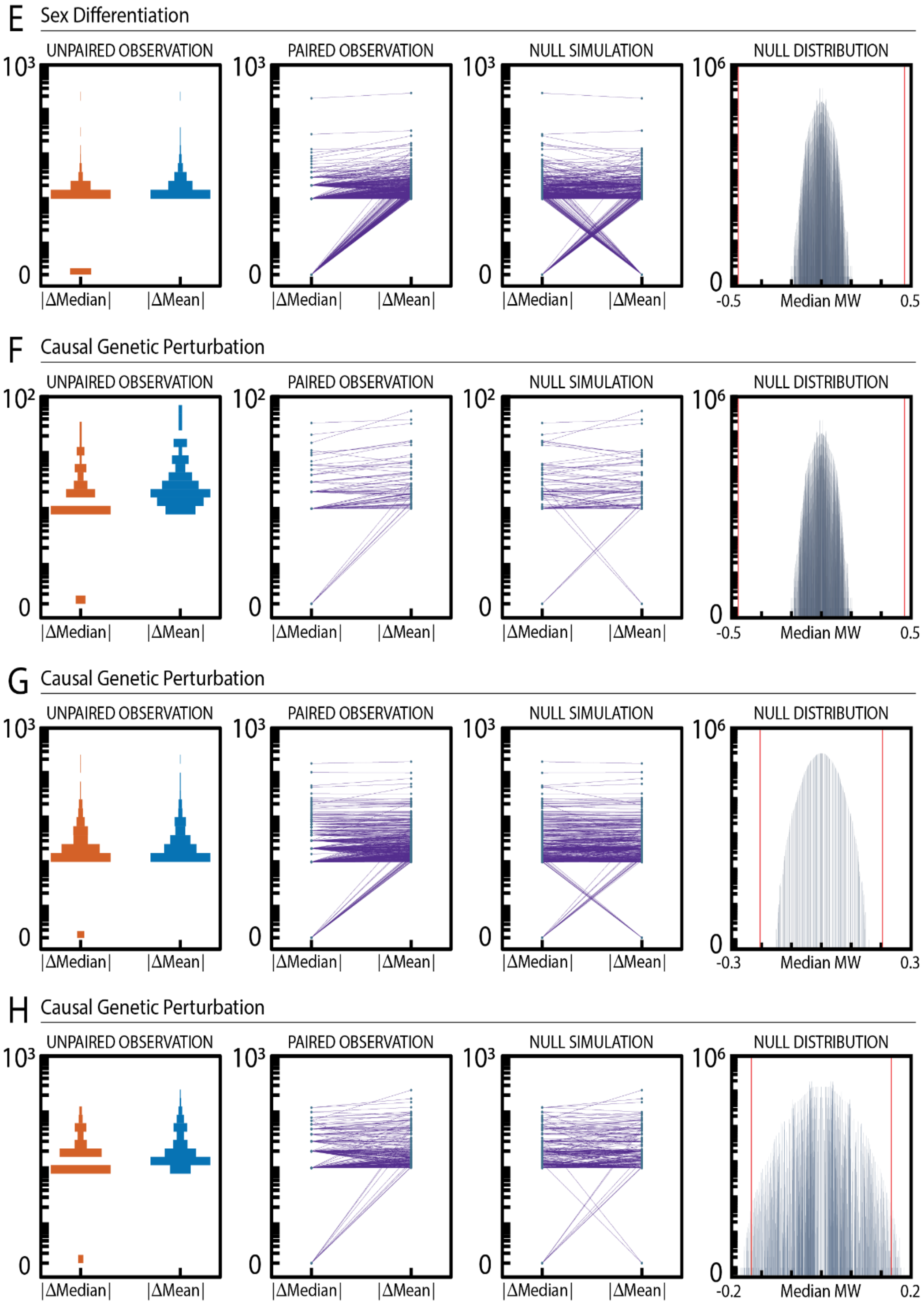


**Figure S7, continued. Panels E–H. E**. Mouse kidney sex comparison. **F**. *Mir-365* perturbation in cardiomyocytes. **G**. *Zeb1* knockdown in differentiating T cells. **H**. *Pdx1*-associated CRISPRa. Column definitions and the metaweight statistic are as described for panels **A–D**. All four comparisons on this page show unpaired observations, paired observations, a null simulation, and the null distribution.

**Table S1. Examples of tail, modal, and mixed expression changes in individual genes.** Genes are grouped by dataset. Each row pairs a qualitative distribution-change classification with the gene’s metaweight, the median and mean in each group, and the group-specific weight (mean – median). Group identities are indicated within each dataset block. Continued on the following page.

| Data set | Qualitative tail behavior category | Gene name | MetaWeight | Group 1 median | Group 1 mean | Group 1 weight (mean − median) | Group 2 median | Group 2 mean | Group 2 weight (mean − median) |
|---|---|---|---|---|---|---|---|---|---|
| **crelox hem**<br>Group 1. Control<br>Group 2. Parasite | Massive tail shift | Prss34 | 11.594 | 0 | 0.067 | 0.067 | 0 | 11.661 | 11.661 |
| | Massive tail shift | MCPt8 | 10.100 | 0 | 0.085 | 0.085 | 0 | 10.185 | 10.185 |
| | Decent tail shift | Hmgb2 | 2.817 | 1 | 1.148 | 0.148 | 1 | 3.965 | 2.965 |
| | Decent tail shift | Srgn | 2.715 | 2 | 2.312 | 0.312 | 2 | 5.026 | 3.026 |
| | Decent tail shift | Lgals1 | 2.186 | 0 | 1.112 | 1.112 | 0 | 3.297 | 3.297 |
| | Decent modal shift | Tpt1 | −0.802 | 91 | 93.506 | 2.506 | 99 | 100.704 | 1.704 |
| | Mixed Case | Rps27 | −1.568 | 51 | 52.965 | 1.965 | 57 | 57.397 | 0.397 |
| | Decent modal shift | Shisa5 | −0.720 | 8 | 8.139 | 0.139 | 7 | 7.859 | 0.859 |
| | Mixed Case | Rps11 | 1.260 | 27 | 29.121 | 2.121 | 36 | 39.381 | 3.381 |
| | Mixed Case | Gltp | −0.942 | 0 | 0.687 | 0.687 | 1 | 0.745 | −0.255 |
| **Dasa 10X rep1**<br>Group 1. DMSO<br>Group 2. Dasa | Decent tail shift | ENSG00000286122-AC016074.2 | 1.183 | 0 | 1.186 | 1.186 | 0 | 0.003 | 0.003 |
| | Decent tail shift | ClCa1 | 1.036 | 0 | 1.043 | 1.043 | 0 | 0.007 | 0.007 |
| | Decent tail shift | ENSG00000241956-AC109466.1 | 1.012 | 0 | 1.059 | 1.059 | 0 | 0.047 | 0.047 |
| | Decent tail shift | BACH2 | 0.965 | 0 | 1.282 | 1.282 | 0 | 0.317 | 0.317 |
| | Decent tail shift | NEAT1 | 0.816 | 3 | 4.133 | 1.133 | 3 | 3.316 | 0.316 |
| | Mixed Case | Malat1 | −27.771 | 376 | 452.309 | 76.309 | 464 | 512.538 | 48.538 |
| | Decent modal shift | MIR548XHG | −0.879 | 4 | 5.808 | 1.808 | 6 | 6.928 | 0.928 |
| | Mixed Case | STXBP5 | 1.877 | 16 | 18.767 | 2.767 | 3 | 3.890 | 0.890 |
| | Mixed Case | SLC25A37 | 1.773 | 3 | 4.562 | 1.562 | 28 | 31.335 | 3.335 |
| | Mixed Case | HBZ | 9.641 | 1 | 2.729 | 1.729 | 84 | 95.370 | 11.370 |
| **Dasa 10X rep2**<br>Group 1. DMSO<br>Group 2. Dasa | Decent tail shift | CLCA1 | 1.277 | 0 | 1.282 | 1.282 | 0 | 0.004 | 0.004 |
| | Decent tail shift | AFF3 | 0.892 | 0 | 1.087 | 1.087 | 0 | 0.195 | 0.195 |
| | Decent tail shift | ENSG00000286122-AC016074.2 | 1.423 | 0 | 1.425 | 1.425 | 0 | 0.002 | 0.002 |
| | Decent tail shift | PLCG2 | 1.812 | 5 | 5.943 | 0.943 | 9 | 11.754 | 2.754 |
| | Decent tail shift | ENSG00000241956-AC109466.1 | 1.159 | 0 | 1.196 | 1.196 | 0 | 0.037 | 0.037 |
| | Mixed Case | HBZ | 7.611 | 1 | 2.680 | 1.680 | 73 | 82.291 | 9.291 |
| | Mixed Case | RPL13A | 1.274 | 14 | 15.906 | 1.906 | 4 | 4.632 | 0.632 |
| | Mixed Case | KCNQ5 | 1.627 | 6 | 7.832 | 1.832 | 0 | 0.205 | 0.205 |
| | Decent modal shift | SF1 | −0.811 | 2 | 1.948 | −0.052 | 0 | 0.759 | 0.759 |
| | Decent modal shift | PSMA2 | −0.832 | 2 | 1.852 | −0.148 | 0 | 0.684 | 0.684 |
| | Mixed Case | Malat1 | 41.473 | 424 | 510.049 | 86.049 | 393 | 437.576 | 44.576 |

Group numbers refer to the labels within each dataset block.

Group weight = mean − median, computed before rounding. Means and weights are shown to three decimals.

**Table S1, continued.** Additional gene examples from the BD Rhapsody AML, mouse kidney, and ParseBio datasets. Column definitions are as described on the preceding page.

| Data set | Qualitative tail behavior category | Gene name | MetaWeight | Group 1 median | Group 1 mean | Group 1 weight (mean − median) | Group 2 median | Group 2 mean | Group 2 weight (mean − median) |
|---|---|---|---|---|---|---|---|---|---|
| **BDRhap**<br>Group 1. KASUMI<br>Group 2. KGa-1 | Decent tail shift | MPO | 3.950 | 0 | 4.005 | 4.005 | 0 | 0.054 | 0.054 |
| | Decent tail shift | CXCL8 | 1.665 | 0 | 1.700 | 1.700 | 0 | 0.035 | 0.035 |
| | Decent tail shift | NCAM1 | 1.040 | 0 | 0.012 | 0.012 | 0 | 1.052 | 1.052 |
| | Decent tail shift | LTB | 0.886 | 0 | 0.012 | 0.012 | 0 | 0.898 | 0.898 |
| | Decent tail shift | ASPM | 1.159 | 1 | 1.411 | 0.411 | 1 | 2.570 | 1.570 |
| | Mixed Case | TUBA1B | 1.495 | 76 | 77.355 | 1.355 | 38 | 37.861 | −0.139 |
| | Mixed Case | CRISP3 | 1.051 | 0 | 0.106 | 0.106 | 12 | 13.157 | 1.157 |
| | Mixed Case | RPL37 | 1.448 | 90 | 92.730 | 2.730 | 23 | 24.281 | 1.281 |
| | Mixed Case | TUBA1C | 1.490 | 11 | 13.780 | 2.780 | 4 | 5.290 | 1.290 |
| | Mixed Case | KPNA2 | 1.499 | 5 | 7.466 | 2.466 | 2 | 2.967 | 0.967 |
| | Mixed Case | NCL | 0.997 | 15 | 15.571 | 0.571 | 15 | 16.568 | 1.568 |
| | Decent modal shift | PRDx6 | −0.148 | 5 | 5.194 | 0.194 | 4 | 4.343 | 0.343 |
| | Mixed Case | Plek | −2.284 | 9 | 9.789 | 0.789 | 6 | 9.074 | 3.074 |
| | Decent modal shift | PSMB5 | −0.079 | 3 | 3.096 | 0.096 | 2 | 2.175 | 0.175 |
| | Decent modal shift | SPCS1 | −0.919 | 4 | 3.873 | −0.127 | 1 | 1.792 | 0.792 |
| | Mixed Case | HNRNPC | −0.928 | 25 | 25.159 | 0.159 | 13 | 14.086 | 1.086 |
| | Decent modal shift | SEPT6 | −1.003 | 4 | 3.824 | −0.176 | 2 | 2.827 | 0.827 |
| **MF Mouse Kidney**<br>Group 1. MALE<br>Group 2. FEMALE | Decent tail shift | Cyp7b1 | 2.463 | 0 | 2.667 | 2.667 | 0 | 0.204 | 0.204 |
| | Decent tail shift | Slc6a15 | 1.477 | 0 | 0.348 | 0.348 | 0 | 1.825 | 1.825 |
| | Decent tail shift | Slc13a1 | 4.378 | 0 | 0.532 | 0.532 | 0 | 4.909 | 4.909 |
| | Decent tail shift | Slc7a12 | 3.320 | 0 | 0.056 | 0.056 | 0 | 3.377 | 3.377 |
| | Decent tail shift | Slc7a13 | 1.702 | 0 | 1.713 | 1.713 | 0 | 0.010 | 0.010 |
| | Decent tail shift | Nceh1 | 1.388 | 0 | 0.434 | 0.434 | 0 | 1.822 | 1.822 |
| | Decent tail shift | Slc16a14 | 1.426 | 0 | 0.388 | 0.388 | 0 | 1.814 | 1.814 |
| | Decent tail shift | Robo2 | 1.558 | 0 | 0.227 | 0.227 | 0 | 1.786 | 1.786 |
| | Decent tail shift | Abca13 | 2.679 | 0 | 5.571 | 5.571 | 0 | 8.250 | 8.250 |
| | Noticeable tail shift | Gls | 1.569 | 1 | 1.785 | 0.785 | 1 | 3.354 | 2.354 |
| | Mixed Case | Slc5a12 | 12.112 | 0 | 2.635 | 2.635 | 0 | 14.747 | 14.747 |
| | Mixed Case | Erbb4 | 5.863 | 0 | 7.951 | 7.951 | 0 | 13.814 | 13.814 |
| | Mixed Case | Pde4d | 16.860 | 3 | 8.734 | 5.734 | 12 | 34.593 | 22.593 |
| | Mixed Case | Slc12a1 | 4.673 | 0 | 11.555 | 11.555 | 0 | 16.227 | 16.227 |
| | Mixed Case | Nceh1 | 1.388 | 0 | 0.434 | 0.434 | 0 | 1.822 | 1.822 |
| | Mixed Case | Erbb4 | 5.863 | 0 | 7.951 | 7.951 | 0 | 13.814 | 13.814 |
| | Mixed Case | Umod | 1.793 | 0 | 1.776 | 1.776 | 0 | 3.568 | 3.568 |
| | Mixed Case | Mecom | −2.735 | 5 | 7.271 | 2.271 | 0 | 9.536 | 9.536 |
| **Parsebio** | Mixed Case | Rn18s-rs5_ENSMUSG00000119584 | 9.607 | 5 | 28.409 | 23.409 | 5 | 18.801 | 13.801 |

Group numbers refer to the labels within each dataset block. Parsebio: Group 1 = K1_WT; Group 2 = K6_HFD.

Group weight = mean − median, computed before rounding. Means and weights are shown to three decimals. Original duplicate rows retained.

**Table S2. Datasets, experimental comparisons, and data provenance.** The inventory lists biological systems, experimental design, assay, comparison groups, multiplexing procedures, accessions, cell or nucleus counts, and source citations. Panel labels refer to main-text Figure 4 where applicable. Additional datasets used for individual-gene examples or within-sample analyses are listed separately.

| Panel | Biological system | | | Experimental design | | Dataset provenance | | | | |
| --- | --- | --- | --- | --- | --- | --- | --- | --- | --- | --- |
| **Panel** | **Dataset** | **Organism / biological material** | **Assay / sequencing modality** | **Biological comparison** | **Technical multiplexing** | **Accession** | **Cells in condition 1** | **Cells in condition 2** | **Citation** | **Citation / DOI URL** |
| **4A** | **Liver cancer (MERFISH)** | Homo sapiens; hepatocellular carcinoma tissue | MERFISH spatial RNA imaging (not sequencing) | Tumor cells from a cemiplimab responder versus a non-responder. | No pooled-sample barcode demultiplexing is reported for this comparison. Tissue regions were imaged separately and retain patient/region identities. MERFISH multiplexes RNA targets through imaging barcodes; that is distinct from sample multiplexing. | Zenodo 7758080 | 207,553 (responder) | 283,526 (non-responder) | Magen A et al. (2023). Intratumoral dendritic cell-CD4+ T helper cell niches enable CD8+ T cell differentiation following PD-1 blockade in hepatocellular carcinoma. Nature Medicine. | https://doi.org/10.1038/s41591-023-02345-0 |
| **4B** | **Lung tumors (Parse)** | Mus musculus; mouse lung tumor models | Parse Evercode Whole Transcriptome v3 scRNA-seq | KPN1.1 tumors: high-fat-diet mouse K1 versus control-diet mouse K6. | Parse split-pool combinatorial barcoding preserved sample identity using the initial sample-specific wells. Twenty-four tumor samples were processed together through three rounds of barcoding; each sample used two neighboring initial wells. The sample barcode map enables K1 and K6 to be selected from the pooled library. | GSE280717 | K1 HFD: 20,000 | K6 control diet: 20,000 | Patnaik SK (2025). Gene expression profile at single cell level of mouse lung cancer cell-line tumors grown subcutaneously in adult male C57BL/6 mice with and without high-fat diet-induced obesity. GEO dataset GSE280717. | https://www.ncbi.nlm.nih.gov/geo/query/acc.cgi?acc=GSE280717 |
| **4C** | **AML cell lines (BD Rhapsody)** | Homo sapiens; KG-1a and Kasumi-1 cell lines | BD Rhapsody Whole Transcriptome Analysis scRNA-seq | Kasumi-1 versus KG-1a AML cell lines. | Antibody-based sample barcoding used the BD Single-Cell Multiplexing Kit (633781). Four labeled samples were pooled on one Rhapsody cartridge: KG-1a, Kasumi-1, and two K562 samples used for another study. Sample Tags identify the two AML cell-line populations selected here. This is not the CellPlex method used by another experiment in the same accession. | GSE279118; GSM8561766 | KG-1a: 4,414 | Kasumi-1: 4,871 | Zhang Y et al. (2026). Dynamic heterogeneity towards drug resistance in AML cells is primarily driven by epigenomic mechanism unveiled by multi-omics analysis. Journal of Advanced Research 80:487-501. | https://doi.org/10.1016/j.jare.2025.05.038 |
| **4D** | **Helminth infection** | Mus musculus; splenic CD8+ T cells | 10x Chromium Single Cell 3' v3 scRNA-seq | WT CD8+ effector T cells: H. polygyrus infection versus uninfected/PBS control (GSM7124116 versus GSM7124118). | Antibody-based sample hashing: splenic CD8+ T-cell samples were labeled with BioLegend TotalSeq mouse Hashtags 1-6 before pooling and 10x capture. Hashtag libraries were processed with CITE-seq-Count. BD Sample Tags belong to the separate mesenteric-lymph-node experiment, not these selected 10x samples. | GSE228564 | PBS control: 7,762 | H. polygyrus: 7,209 | Yang B et al. (2025). IL-4 induces CD22 expression to restrain the effector program of virtual memory T cells. Science Immunology. | https://doi.org/10.1126/sciimmunol.adk4841 |
| **4E** | **Kidney sex comparison** | Mus musculus; kidney nuclei | 10x Chromium Multiome: single-nucleus RNA + ATAC | Female versus male kidney proximal-tubule nuclei. | No pooled-sample hashing is reported for the selected sex comparison. Samples were processed as separate multiome libraries, with RNA and ATAC measured from the same nuclei. Pairing RNA and ATAC modalities is different from multiplexing biological samples. | GSE225566 | 7,352 nuclei | 10,639 nuclei | Xiong L et al. (2023). Direct androgen receptor control of sexually dimorphic gene expression in the mammalian kidney. Developmental Cell. | https://doi.org/10.1016/j.devcel.2023.08.010 |
| **4F** | **miR-365 cardiomyocytes** | Homo sapiens; iPSC-derived cardiomyocytes | 10x Chromium Single Cell 3' v2 scRNA-seq | Healthy human iPSC-derived cardiomyocytes: mimic-365 versus antimiR-365 (RFP expression comparison). | The two selected healthy-cell treatments were captured in separate 10x libraries; sample hashing is not reported for this comparison. TotalSeq-A antibody hashing was used for the separate LQT1 experiment in the same accession and was not used for these healthy-cell samples. | GSE185688 | Mimic-365: 3,275 | AntimiR-365: 2,724 | Esfandyari D et al. (2022). MicroRNA-365 regulates human cardiac action potential duration. Nature Communications. | https://doi.org/10.1038/s41467-021-27856-7 |
| **4G** | **ZEB1 knockdown** | Homo sapiens; primary naive CD4+ T cells differentiated into Th17 cells | 10x Genomics Single Cell 5' v1 scRNA-seq | Day-5 human Th17 cells: siZEB1 versus siCTL, following siRNA transfection of naive CD4+ T cells. | Antibody-based cell hashing used BioLegend oligonucleotide-conjugated antibodies; the paper lists 394663 for day-5 siCTL and 394667 for day-5 siZEB1. Hashtag identity supports condition-specific subsetting. GEO describes samples spanning days 1 and 5; cell barcodes alone do not identify the day-5 subset. | GSE179835 | siZEB1 (day 5): 1,852 cells (post-QC) | siCTL (day 5): 2,011 cells (post-QC) | Qian Y et al. (2021). ZEB1 promotes pathogenic Th1 and Th17 cell differentiation in multiple sclerosis. Cell Reports 36(8):109602. | https://doi.org/10.1016/j.celrep.2021.109602 |
| **4H** | **PDX1-associated CRISPRa** | Homo sapiens; H1 embryonic stem cells | 10x Chromium Single Cell 3' v3.1 scRNA-seq plus gRNA capture | PDX1-associated CRISPRa perturbation versus comparator/control. | Perturbations were pooled and identified through MS2-CROP guide-RNA capture alongside each cell's transcriptome. Candidate-CCR and negative-control library cells were mixed 97:3 for separate low- and high-MOI screens. This is genetic perturbation multiplexing, not antibody sample hashing; low-MOI data combine seven 10x reactions and high-MOI data one. | GSE290596 | GSM8817947: 25,714 cells (post-QC, downsampled) | GSM8817949: 24,301 cells (post-QC) | Pulecio J et al. (2026). Functional chromatin signatures premark future lineage-specific enhancers. Cell Genomics 6(5):101189. | https://doi.org/10.1016/j.xgen.2026.101189 |
| | **Dasatinib rep 1** | Homo sapiens; K562 leukemia cell line | 10x Genomics Multiome RNA + ATAC with CRISPR guide capture (CAT-ATAC); RNA analyzed here | DMSO control versus dasatinib treatment; replicate 1. | CRISPR guide-RNA capture (CAT-ATAC) identifies genetic perturbations alongside paired RNA and ATAC profiles. DMSO and dasatinib treatments have separate replicate-specific libraries; guide capture is distinct from antibody sample hashing. | GSE288996<br>DMSO: GSM8780566<br>Dasatinib: GSM8780564 | DMSO 1: 11,790 | Dasatinib 1: 10,038 | Shevade K et al. (2025). Simultaneous single-cell CRISPR, RNA, and ATAC-seq enables multiomic CRISPR screens to identify gene regulatory relationships. bioRxiv (preprint). | https://www.biorxiv.org/content/10.1101/2025.02.11.637716v2 |
| | **Dasatinib rep 2** | Homo sapiens; K562 leukemia cell line | 10x Genomics Multiome RNA + ATAC with CRISPR guide capture (CAT-ATAC); RNA analyzed here | DMSO control versus dasatinib treatment; replicate 2. | CRISPR guide-RNA capture (CAT-ATAC) identifies genetic perturbations alongside paired RNA and ATAC profiles. DMSO and dasatinib treatments have separate replicate-specific libraries; guide capture is distinct from antibody sample hashing. | GSE288996<br>DMSO: GSM8780567<br>Dasatinib: GSM8780565 | DMSO 2: 12,328 | Dasatinib 2: 13,551 | Shevade K et al. (2025). Simultaneous single-cell CRISPR, RNA, and ATAC-seq enables multiomic CRISPR screens to identify gene regulatory relationships. bioRxiv (preprint). | https://www.biorxiv.org/content/10.1101/2025.02.11.637716v2 |
| | **Lymphocytes (PBMC, FACS-sorted)** | Homo sapiens; FACS-purified peripheral blood B cells, NK cells and CD14+ monocytes | 10x Genomics GemCode 3' scRNA-seq | N/A | N/A | 10x Genomics public datasets | 21,801 | N/A | Zheng GXY et al. (2017). Massively parallel digital transcriptional profiling of single cells. Nature Communications 8:14049. | https://doi.org/10.1038/ncomms14049 |
| | **BDRhap (PBMC, BD Rhapsody)** | Homo sapiens; CD45+ peripheral blood mononuclear cells from healthy donors | BD Rhapsody targeted scRNA-seq (492-gene immune panel) | N/A | N/A | GSE135325 | 13,387 | N/A | Mair F et al. (2020). A targeted multi-omic analysis approach measures protein expression and low-abundance transcripts on the single-cell level. Cell Reports 31:107499. | https://doi.org/10.1016/j.celrep.2020.03.063 |
| | **VizGen (Mouse brain, MERFISH)** | Mus musculus; one coronal brain slice | MERFISH spatial RNA imaging (not sequencing), ~600 genes | N/A | N/A | No accession; count matrix provided by Z. Hemminger and R. Wollman (see Methods) | 50,000 | N/A | Vizgen. MERFISH Mouse Brain Receptor Map. | https://info.vizgen.com/mouse-brain-map |

**Table S3. Sample preprocessing and quality-control thresholds.** The table lists preprocessing steps and sample-specific thresholds for genes per cell, UMI counts per cell, and mitochondrial counts. Cells or nuclei were retained according to the thresholds shown. Preprocessing steps were applied before filtering. Panel labels refer to main-text Figure 4 where applicable.

| Panel | Sample | | Pre-processing | Quality control thresholds (cells retained) | | |
|---|---|---|---|---|---|---|
| | **Dataset** | **Sample** | **Steps before filtering** | **Genes per cell** | **UM counts per cell** | **Mitochondrial counts (%)** |
| **4B** | Lung tumors (Parse) | K1 (high-fat diet) | Randomly downsampled from 133,849 to 20,000 cells | < 5,000 (no lower bound) | < 20,000 (no lower bound) | < 30 |
| **4B** | Lung tumors (Parse) | K6 (control diet) | Randomly downsampled from 84,677 to 20,000 cells | < 4,500 (no lower bound) | < 20,000 (no lower bound) | < 30 |
| **4D** | Helminth infection | GSM7124116 (H. polygyrus) | None | > 1,000 and < 5,000 | > 2,500 and < 30,000 | < 14.5 |
| **4D** | Helminth infection | GSM7124118 (PBS control) | None | > 1,000 and < 5,000 | > 2,500 and < 15,000 | < 15 |
| **4E** | Kidney sex comparison | GSM7050396 (female, replicate 2) | Post-QC matrix from the original authors | > 500 and < 7,500 | < 28,000 (no lower bound) | < 1.2 |
| **4E** | Kidney sex comparison | GSM7050390 (male, replicate 3) | Post-QC matrix from the original authors | > 500 and < 3,500 | < 10,600 (no lower bound) | < 1.5 |
| **4F** | miR-365 cardiomyocytes | GSM5621619 (mimic-365) | None | > 1,800 and < 6,500 | > 2,500 and < 45,000 | < 30 |
| **4F** | miR-365 cardiomyocytes | GSM5621620 (antimiR-365) | None | > 1,800 and < 6,500 | > 1,500 and < 25,000 | < 35 |
| **4G** | ZEB1 knockdown | GSM5434863 (siCTL), day 5 | Day-5 cells isolated by a day-5 / day-1 hashtag count ratio ≥ 5 | > 500 and < 6,000 | > 5,000 and < 43,000 | < 30 |
| **4G** | ZEB1 knockdown | GSM5434864 (siZEB1), day 5 | Day-5 cells isolated by a day-5 / day-1 hashtag count ratio ≥ 5 | > 500 and < 6,000 | > 5,000 and < 43,000 | < 30 |
| **4H** | PDX1-associated CRISPRa | GSM8817947 | Randomly downsampled to 25,978 cells | > 1,000 and < 9,000 | > 2,500 and < 40,000 | < 15 |
| **4H** | PDX1-associated CRISPRa | GSM8817949 | None | > 1,000 and < 8,000 | > 1,000 and < 40,000 | < 15 |
| | Dasatinib rep 1 | GSM8780566 (DMSO, replicate 1) | None | > 1,800 and < 7,000 | > 1,500 and < 35,000 | < 43 |
| | Dasatinib rep 1 | GSM8780564 (dasatinib, replicate 1) | None | > 1,500 and < 7,000 | > 1,500 and < 28,000 | < 35 |
| | Dasatinib rep 2 | GSM8780567 (DMSO, replicate 2) | None | > 1,800 and < 7,000 | > 5,000 and < 38,000 | < 45 |
| | Dasatinib rep 2 | GSM8780565 (dasatinib, replicate 2) | None | > 800 and < 7,000 | > 1,500 and < 25,000 | < 43 |
